# Functional characterization of an intracellular single domain antibody that discrimates gonadotropin receptor constitutive activity

**DOI:** 10.64898/2026.12.02.770780

**Authors:** Camille Gauthier, Pauline Raynaud, Vinesh Jugnarain, Thomas Boulo, Benoît Piégu, Océane Vaugrente, Frédéric Jean-Alphonse, Eric Reiter, Gilles Bruneau, Pascale Crépieux

## Abstract

G protein-coupled receptors are seven-transmembrane receptors involved in most physiological functions. They are highly dynamic proteins that adopt a variety of inactive and active conformations. Upon ligand-binding, the recruitment of signal transduction proteins stabilises selective conformations. Intracellular single-chain antibody fragments derived from camelid antibodies (intra-VHHs) can also stabilize receptor selective conformations, hence they have been extensively used as chaperones to solve the 3D structure of unstable, active GPCRs. However, only few studies report intra-VHH effect on GPCR signaling. The follicle-stimulating hormone receptor and luteinizing hormone receptor are two GPCRs of major importance in reproduction. Here, by phage display and next-generation sequencing, we isolated and characterized an intra-VHH that directly interacts with both hFSHR and LHCGR. Expression of this VHH in mouse Leydig tumor cells decreased steroidogenesis in response to LH. It also decreased FSH- or LH-induced cAMP production in HEK293 cells expressing hFSHR or LHCGR. A salient feature of this intra-VHH is its ability to diminish the constitutive activity of the LHCGR. Hence, iPRC3 can be considered as a negative allosteric modulator of hFSHR and as an allosteric inverse agonist of LHCGR. These findings provide clues to improve the function of gonadotropin receptors in pathological conditions such as precocious puberty, with spontaneous LHCGR mutations.

## Introduction

G protein-coupled receptors (GPCRs) are involved in many physiological responses and pathologies, they are important therapeutic targets, with 43 % of FDA-approved drugs targetting GPCRs (1, 2). GPCRs are cell surface receptors composed of seven transmembrane helices linked by three extracellular loops (ECL) and three intracellular loops (ICL). They also possess an ectodomain and an intracellular domain of variable length. Ligand binding induces conformational changes in the transmembrane and intracellular domains of the receptors and transduces the signal upon G protein and β-arrestin coupling. Since GPCRs are highly dynamic proteins, they have long been difficult to stabilize for structural studies (3). In 2021, 455 GPCRs structures had been deposited in the PDB (4), among which 114 were solved after conformational stabilization with the use of VHHs as chaperone proteins (5).

VHH (or nanobodies) represent the variable fragment of the heavy chain of single-chain camelid antibodies (6)(7). A VHH is composed of 4 framework (FR) and 3 complementarity-determining regions (CDR) which participate to antigen recognition. The small size of VHHs and their particularly protruding and long CDR3 enable them to reach cryptic epitopes (3, 8). These features are exploited to target GPCRs in their extracellular domains (VHHs) for opening therapeutic applications. When expressed in the cell, intracellular VHH (intra-VHHs) can be used as biosensors to detect GPCR activity in various cell compartments (9, 10). However, to date few intra-VHH have been characterized for their ability to modulate GPCR intracellular signaling (5, 11, 12). Among those, iPRC1 targets the 3rd intracellular loop of both the human follicule-stimulating hormone receptor (hFSHR) and the luteinizing hormone receptor (LHCGR in humans and LHR in other species), and causes a steric hindrance to Gαs, hence decreasing the cAMP production and steroidogenesis (13, 14). Another one, iPRC2, profoundly disturbs hFSHR intracellular trafficking, by enhancing receptor accumulation in early endosomes and hampering its recycling to the cell surface (15).

FSHR and LHR bind the FSH and LH glycoprotein hormones, respectively. FSHR regulates the proliferation and terminal differentiation of Sertoli cells that support spermatogenesis throughout life (16), and stimulates folliculogenesis in the ovary (17). LHR is expressed in Leydig cells in the male, where its main function is to regulate steroidogenesis. It is also expressed in thecal cells, granulosa cells, and luteal cells of the ovarian follicle (18, 19), where it also regulates steroid productions, and importantly, is the main driver of ovulation and luteinization in female (18).

FSHR and LHR are class A GPCRs that share common features with a 3^rd^ glycoprotein hormone receptor, the thyroid-stimulating hormone receptor (TSHR) (20). A striking feature that contrasts with other class A GPCRs is the presence of a large ectodomain (∼340 to 420 amino acids) composed of about ten leucine-rich repeats, and a hinge region essential for receptor activation. Upon ligand binding to these receptors, an outward rotation of the ectodomain of 48° in hFSHR (21) and of 45° in the LHCGR (22) leads to conformational changes in the transmembrane domains (TM5, TM6 and TM7). These conformational changes induce the recruitment and activation of G proteins to the receptors, preferentially Gs but also Gi and Gq (18, 23). Activation of Gs stimulates adenylate cyclases that produce the cAMP second messenger, hence leading to PKA activation. In addition, FSHR and LHR directly interact with other protein partners, such as β-arrestins upon GRK phosphorylation of the receptor (24–26), hence leading not only to desensitization and internalization of the receptors, but also to the activation of a complex signaling network (18, 19, 27, 28).

Ligand-independent GPCR activation was first clearly demonstrated by studies using delta-opioid receptor antagonists (29) and has since been documented for many other native GPCRs (30–32). LHCGR exhibits some degree of constitutive activity (33, 34), which is negligeable in hFSHR (34), because of TM3-TM6 and TM6-TM7 ionic locks that are more plastic in LHCGR than in hFSHR (35). This may explain that, unlike LHCGR, hFSHR is refractory to strong gain-of-function mutations in human (34, 36). Nevertheless, three naturally mutations occurring in ICL3 and TM3 endow hFSHR with mild constitutive activity. But their primary effect is increased promiscuity, the mutated hFSHRs becoming responsive to the high choriogonadotropin concentration circulating during the 3^rd^ trimester of pregnancy, a cause of spontaneous ovarian hyperstimulation syndrome (37–39).

Here, we characterized iPRC3, a new intracellular VHH directed against hFSHR and LHCGR. Our results show that this antibody discriminates a receptor with constitutive activity, LHCGR, from one that is devoid of such basal activity, hFSHR. In addition, iPRC3 inhibits the constitutive activity of the LHCGR.

## Results

### Intra-VHH selection

Intra-VHHs were selected by screening an immune phage library after llama immunisation by intra-muscular injection of cDNA encoding hFSHR, LHCGR and hTSHR (13). Membrane fragments of hFSHR-expressing HEK293A cells were used to select VHHs on the native hFSHR, as described in the Experimental Procedure section. Mock-transfected cells membrane fragments were used as control condition. Using this selection strategy, the iPRC3 intra-VHH sequence was found 2,145/ 100,000 NGS sequences. To validate that iPRC3 could be used as an intracellular antibody, its proper expression and propensity to form aggregates were verified by confocal microscopy. Both iPRC3 and the NR nonrelevant antibody (13, 15) fused to mCherry were properly expressed in HEK293A cells and exhibited no signs of aggregation **(Figure S1A)**. Furthermore, intracellular expression of iPRC3 or NR only marginally modified hFSHR **(Figure S1B)** or LHCGR **(Figure S1C)** expression at the plasma membrane.

### Intra-VHH iPRC3 binds both hFSHR and LHCGR

The binding of iPRC3 to hFSHR in a cellular context was investigated by BRET, using a receptor fused to the luciferase RLuc8 BRET donor, and the VHH fused to the fluorescent eYFP-derived Venus BRET acceptor. iPRC3 showed a high, dose-dependent binding to hFSHR, in comparison to the unrelated Vasopressin type 2 receptor V2 (**Figure 1A**). The presence of FSH did not affect iPRC3 binding to the hFSHR (**Figure 1B**), suggesting that iPRC3 recognizes active and inactive conformations of hFSHR. Similarly, iPRC3 significantly interacted with LHCGR, a closely related member of the glycoprotein hormone receptor family (**Figure 1C**). Even though iPRC3 binding was slightly better in presence LH, this difference did not reach significance (**Figure 1D**). Binding assays to several other GPCRs, such as V1A and V1B, CXCR4 and PTH1, confirmed the specificity of iPRC3 for hFSHR and LHCGR gonadotropin receptors (**Figure 1E**).

**Figure 1.**
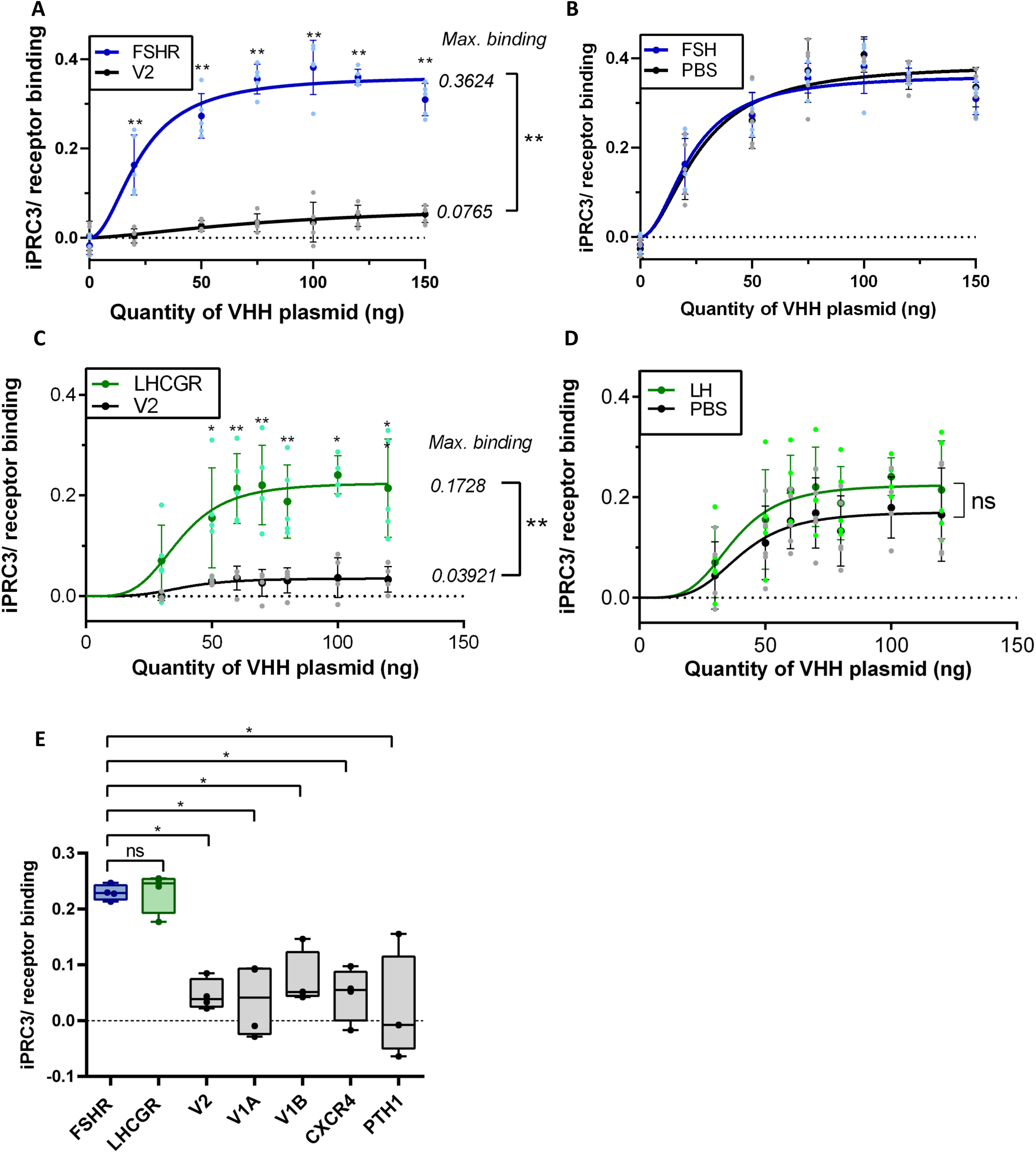
iPRC3 interacts with both hFSHR and LHCGR. A, HEK293A cells were transfected with plasmids encoding hFSHR or hV2 C-terminally fused to Rluc8 and increasing amounts of plasmid encoding iPRC3-Venus. Cells were stimulated with 3.3 nM FSH or 100 nM AVP for 20 minutes (N=5). B, Comparison of iPRC3-hFSHR interaction in the presence of 3.3 nM FSH and in unstimulated conditions (N=5). C, Same experiment as in A, except that cells were transfected with a plasmid encoding LHCGR and stimulated with 3.3 nM of LH (N=5). D, Comparison of iPRC3-LHCGR interaction in the presence of 3.3 nM LH and in unstimulated conditions (N=5). E, BRET binding assay comparing the binding of a fixed amount of iPRC3-Venus to hFSHR-RLuc8, V1A-RLuc8, V1B-RLuc8, CXCR4-RLuc8 or PTH1-RLuc8, in HEK293A cells stimulated with either 3.3 nM FSH, 100 nM AVP, 250 nM SDF1α or 10 nM PTH, respectively (N=4). Data are expressed as BRET ratios after 20 min of stimulation normalized to the signals obtained with a nonrelevant intra-VHH (NR) fused to Venus, ± SD. In A and C, statistics compare Bmax values and values obtained with each dose of intra-VHH.

### Physiological consequence of iPRC3 expression in Leydig cells

The primary sequences of the intracellular regions of LHCGR and mouse LHR (mLHR) being highly conserved (87% homology, including the 3 ICLs and the carboxyterminal domain), iPRC3 was expressed in a physiologically relevant model, the murine Leydig tumoral cell line (mLTC-1), that endogenously expresses LHR and produces steroids. When compared to a NR, iPRC3 significantly decreased the production of progesterone (**Figure 2A**) and testosterone (**Figure 2B**) in response to LH. It is well-known that the transcription of steroidogenic enzymes, such as STARD1 and CYP19, depends on cAMP/ PKA-dependent transcriptional activity upon CREB phosphorylation (40, 41) (42, 43). Measuring CRE-luciferase reporter gene activity in mLTC-1 transiently expressing iPRC3 or NR revealed an inhibitory effect of iPRC3 (**Figure 2C**) and, as expected, iPRC3 significantly reduced LH-induced cAMP production measured by HTRF (**Figure 2D**).

**Figure 2.**
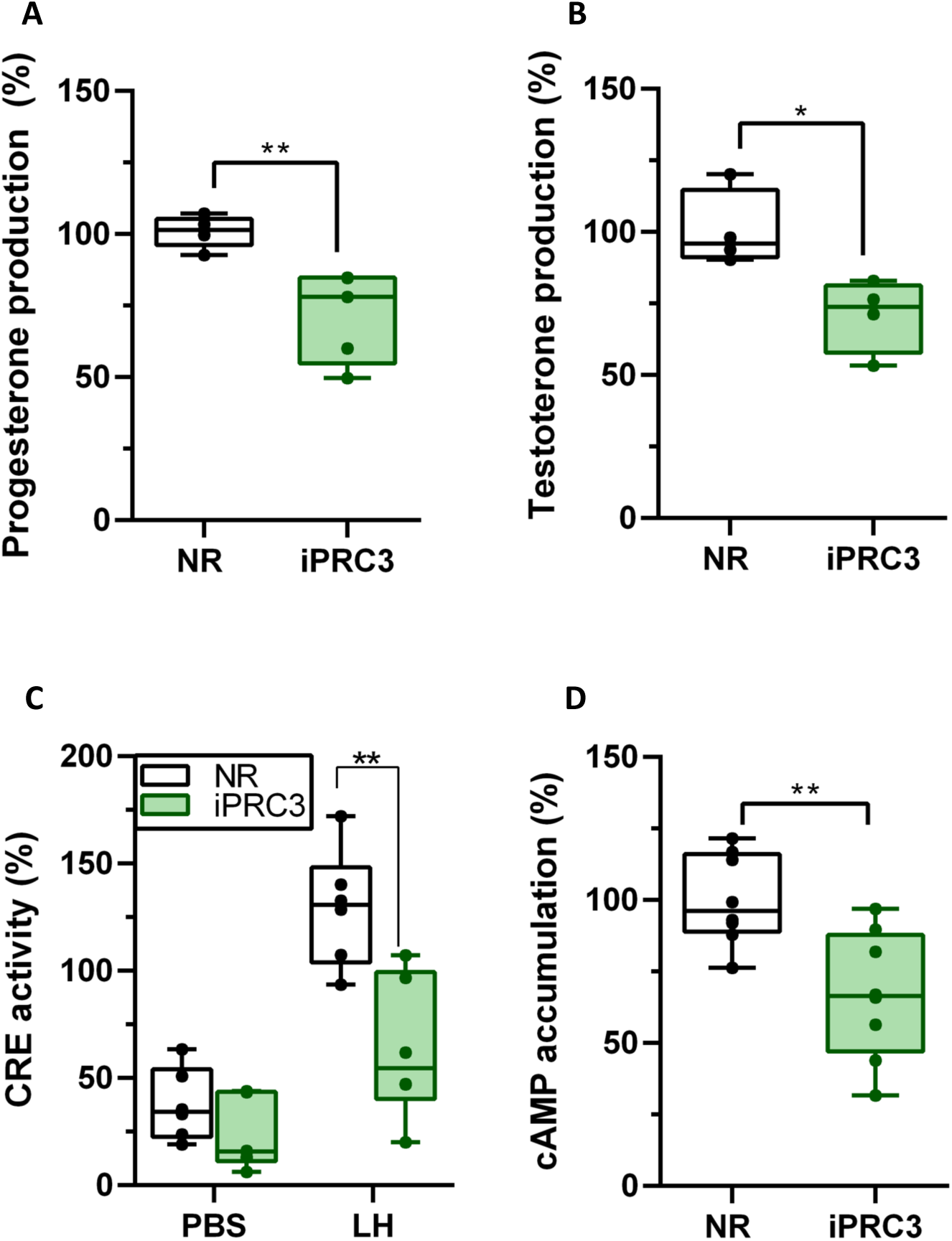
iPRC3 impairs LH-induced steroidogenesis and cAMP-dependent signaling in mLTC-1. A, Progesterone and B, Testosterone production was measured by HTRF in extracellular media of mLTC-1 expressing iPRC3 or NR that were stimulated for 3 hours with 0.1 nM LH (N=5 and 4 respectively). C, CRE-dependent luciferase activity was measured in mLTC-1 cells expressing iPRC3 and NR. Cells were stimulated for 6 hours with 0.1 nM of LH or left untreated (N=6). D, Measurement of extracellular cAMP secreted by mLTC-1 cells transiently expressing iPRC3 or NR, by HTRF. Cells were stimulated for 3 h with 0.1 nM of LH (N=8). Data are expressed as the means **±** S.D of the maximal response to LH in the absence of VHH (empty vector, EV).

### Effect of iPRC3 on Gs-dependent signalling at hFSHR and LHCGR in HEK293 cells

Both hFSHR and LHCGR primarily couple to Gs (44). To gain mechanistics insights on the consequences of iPRC3 expression on gonadotropin receptor activity, Gs-dependent signaling was examined in HEK293A cells. First, ligand-induced cAMP production was reduced at both LHCGR (**Figure 3A**) and hFSHR (**Figure 3D**), but remained unaffected at the β2-adrenoceptor **(Figure S2)**. As expected from this inhibitory effect on cAMP production, iPRC3 also reduced CRE-dependent activity induced by LH (**Figure 3B**) or by FSH (**Figure 3E**). Reduced cAMP production and CRE activity could be explained by an impaired Gαs recruitment to the receptor. However, the recruitment of mini-Gs in the presence of iPRC3 was not altered significantly in response to either LH (**Figure 3C**) or FSH (**Figure 3F**).

**Figure 3.**
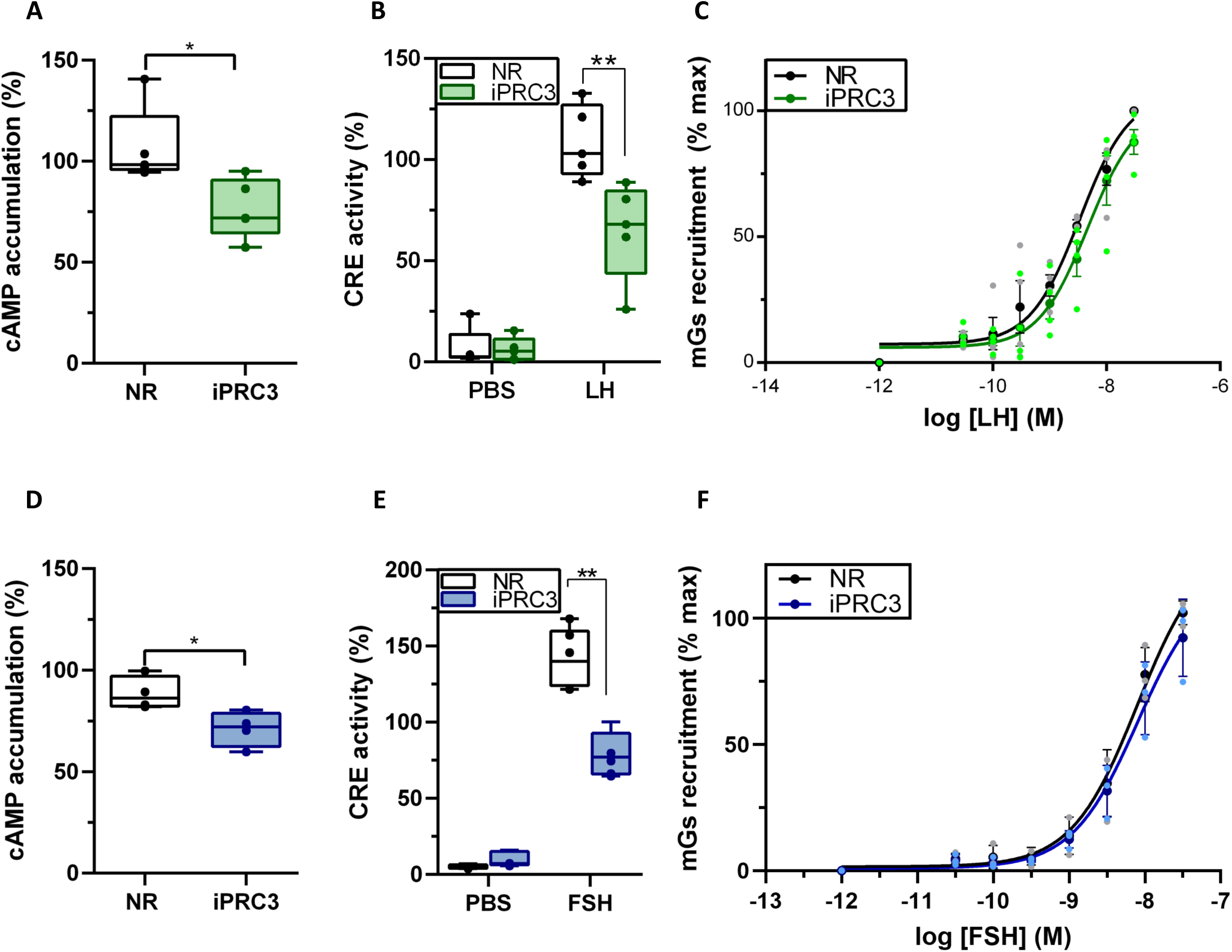
iPRC3 affects LH and FSH-induced Gs-dependent signalling. Total cAMP production was measured by HTRF in HEK293A cells transiently expressing A, LHCGR or D, hFSHR with iPRC3 or NR. Cells were respectively stimulated for 15 min with 3.3 nM of LH (N=5) or with 0.3 nM FSH (N=4), or were left unstimulated. CRE-dependent transcriptional activity was measured by luminescence in HEK293A cells transiently expressing B, LHCGR (N=4) or E, hFSHR (N=6) with iPRC3 or NR. Cells were stimulated for 6 hours with, respectively, 3.3 nM of LH or 33 nM FSH or were left unstimulated. mini-Gs recruitment was measured by BRET in HEK293A cells transiently expressing C, LHCGR (N=4) or F, hFSHR (N=3) and iPRC3 or NR. Cells were stimulated for 1 hour with increasing concentrations of FSH or LH. Values represent the % of the maximal signal in the absence of VHH (empty vector, EV) and are expressed as means **±** SD.

The affinity of iPRC3 for the receptors might not be sufficient to compete with mGs.From the above-mentioned result, we hypothesized that artificially increasing the size of iPRC3 might hinder Gαs proper binding to the receptors. Therefore, we engineered a bivalent, biparatopic construct, in an attempt to increase the size and avidity of the antibody. In this construct, iPRC3 was fused with a GSSSS_2_ linker to iPRC1, an intra-VHH that recognizes hFSHR and LHCGR ICL3 (13). Beforehand, we observed that iPRC1-Venus binding on hFSHR was not inhibited by iPRC3-His expression **(Figure S3)** which suggests that they do not compete for the same epitope on the receptor. Then, the iPRC1-iPRC3 biparatopic VHH and derivatives were expressed in HEK293A cells: the iPRC3-iPRC1 construct was tested to determine whether the orientation the respective paratope matters in the possible effect, while with iPRC3-NR and iPRC3-iPRC3 only one epitope was occupied. In these conditions, CRE-dependent activity was dramatically decreased in the presence of iPRC1-iPRC3 or iPRC3-iPRC1 constructs, when compared to conditions where cells were transfected with EV or with an NR-NR bivalent construct (**Figures 4A and 4B**). Inhibition was even more drastic than when only one epitope was occupied, as shown with the iPRC3-NR or iPRC3-iPRC3 constructs. The results were similar whether cells expressed hFSHR (**Figure 4A**) or LHCGR (**Figure 4B**). In addition, mGαs recruitment to hFSHR was impaired by the biparatopic VHH (**Figures 4C, 4E and S4A, S4B, S4C**), suggesting that the inhibitory effect of these bivalent constructs on CRE activity was due to competition with Gαs. Competition is likely mediated by iPRC3 since iPRC1 does not compete directly with Gαs (13), and increasing its apparent size is sufficient to reveal this effect. Interestingly, Gαs binding was competed more efficiently at hFSHR than at the LHCGR (**Figures 4D, 4F and S4D, S4E, S4F**), despite similar levels of inhibition of CRE activity (**Figures 4A and 4B**), suggesting a slightly different mechanism of activation.

**Figure 4.**
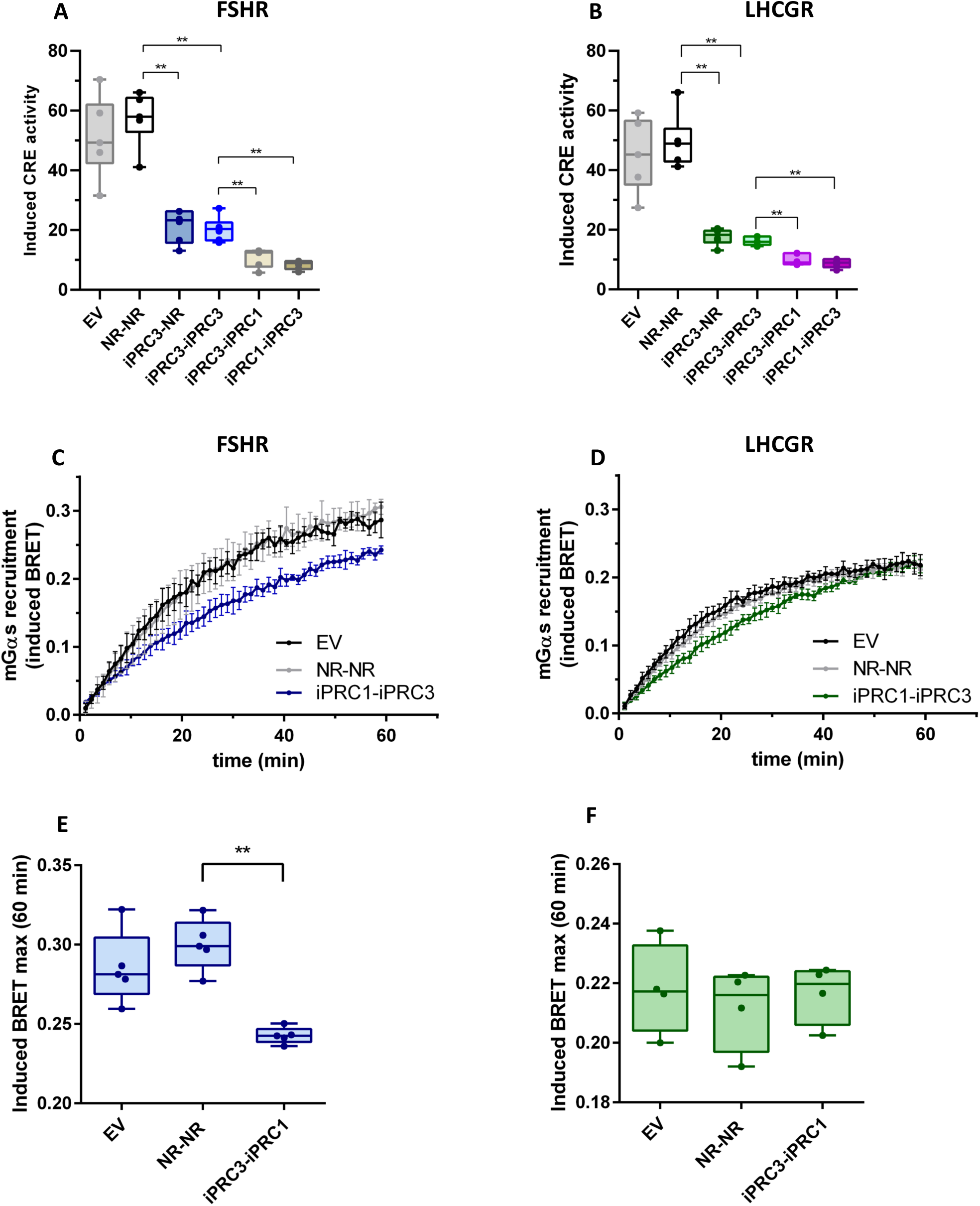
Effect of bivalent conjugates of iPRC3 on Gs-dependent signaling. A, CRE-dependent transcriptional activity was measured in HEK293A cells transiently expressing hFSHR or B, LHCGR, and combinations of bivalent intracellular VHH, as indicated. Cells were stimulated for 6 hours with 33 nM of FSH or with 3.3 nM of LH, or were left unstimulated. Results are subtracted of the values obtained in the absence of hormone and are expressed as the means **±** SD (N=6). C, recruitment of mini-Gs to hFSHR or D, to LHCGR, in conditions where biparatopic VHH were expressed. Cells were stimulated with 3.3 nM of FSH or LH, respectively. In E and F, statistics compare Bmax values obtained with each bivalent. Results represent induced BRET signals and are expressed as the means **±** SD (N=4).

Conversely, we assumed that overexpressing Gαs might alter iPRC3-hFSHR interaction. Gαs overexpression did not alter iPRC3 binding to unstimulated hFSHR, but significantly decreased iPRC3 binding to the active receptor, in agreement with a higher affinity of the receptor for Gαs than for iPRC3 (**Figure 5A**). Likewise, Gαs overexpression strongly inhibited iPRC3 binding to active LHCGR. But strikingly, it also dramatically inhibited iPRC3 binding to the inactive receptor (**Figures 5B and S5A)**. Because of this strong effect of Gαs overexpression on LHCGR in the resting state, it can be assumed that LHCGR is in a pre-coupled conformation at the basal state. This assumption is consistent with previous reports showing that LHCGR is endowed with constitutive activity, while hFSHR is not (33, 34). We have confirmed these past observations by BRET assay, by measuring cAMP production in cells expressing increasing quantities of hFSHR and LHCG encoding plasmids, in the presence of phosphodiesterase inhibitors to limit cAMP degradation (**Figure 5C and S5B)**, and by measuring CRE-dependent activity in similar conditions (**Figures 5D, S5C and S5D)**. Strinkingly, when basal CRE-dependent activity was measured in the presence of iPRC3, it was decreased, whether phosphodiesterase inhibitors were present or not (**Figure 5E**), suggesting that iPRC3 has the ability to inhibit LHCGR constitutive activity, hence acting as an allosteric inverse agonist.

**Figure 5.**
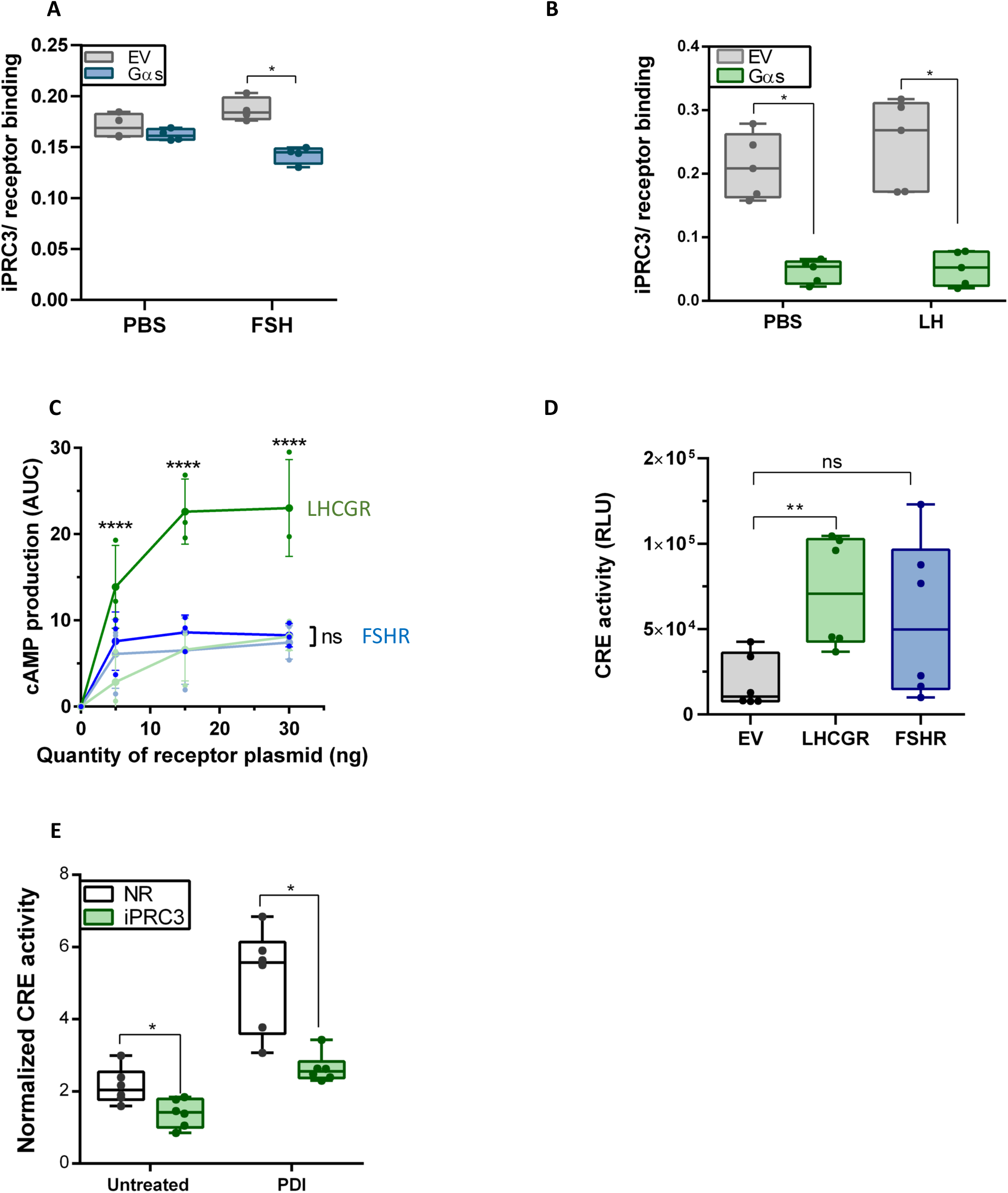
iPRC3 inhibits LHCGR constitutive activity. A, Interaction assay in ΔGαs HEK293A cells transiently expressing hFSHR-RLuc8 and NR-Venus or iPRC3-Venus, in the absence or presence of overexpressed Gαs protein (N = 4). B, Same experiment in cells expressing LHCGR-RLuc8 (N=5). Cells were left untreated or stimulated for 20 minutes with 3.3 nM FSH or 3.3 nM LH. BRET ratios were normalized to the signal obtained in the presence of NR-Venus, and results are expressed as the means **±** SD. C, The cAMP response was measured using a cAMP BRET biosensor, in the presence (dark curves) or absence (light curves) of IBMX and Rolipram phosphodiesterase inhibitors. Values represent the AUC between 0 to 60 minutes of PDI treatment (N=3). D, Basal CRE-dependent transcriptional activity was measured in HEK293A cells transiently expressing LHCGR, hFSHR or empty vector (EV). Cells were incubated with PDI for 6 hours (N=6). E, Basal CRE-dependent transcriptional activity of LHCGR, in presence of iPRC3 or NR, in cells incubated or not with PDI for 6 hours. Data were normalized to the CRE response obtained with EV and results are expressed as the means **±** SD (N=6).

## Discussion

Here, we isolated iPRC3, a new anti-gonadotropin receptor intra-VHH that acts as a negative allosteric modulator of hFSHR and as an allosteric inverse agonist of LHCGR. Functionally, iPRC3 inhibited hormone-induced cAMP production and CRE activity in HEK293 cells, which is consistent with the strong conservation of hFSHR and LHCGR intracellular domains. In mLTC-1, closer to physiology than HEK293 cells, iPRC3 not only inhibited cAMP production and CRE activity, but also progesterone and testosterone secretion. The CRE sequence is regulated by the binding of phosphorylated CREB, that is mediated by several pathways such as cAMP/PKA, MAPK, PLC/PKC and Ca2+/CAMK (45), that are regulated by the hFSHR (28, 46) and LHCGR (18, 47). Importantly, CRE motifs are present in the promoters of steroidogenic enzyme genes, such as *STARD1* and *CYP19A1* (48). Therefore, iPRC3 expression inhibits cAMP production that likely attenuates PKA activity, CREB phosphorylation, and CRE activity, ultimately reducing the transcription of *STARD1* and *CYP19A1*. This cascade of events could explain the decreased progesterone and testosterone production in response to LH.

Despite this impairment of the cAMP response, expression of iPRC3 in the cell only led to a marginal decrease in mGαs recruitment to hFSHR and to LHCGR, that did not reach significance. In contrast, overexpressed full-length Gαs could displace iPRC3 interaction to hormone-activated receptors, likely because of its higher affinity. To increase VHH avidity and/or maximize steric hindrance, we augmented the size of the VHH, by fusing its coding sequence to iPRC1, an intra-VHH recognizing hFSHR ICL3 that also alters the cAMP response without competing with Gαs (13). Although iPRC3 epitope has not been defined in the present study, our competition experiments indicate that iPRC1 and iPRC3 do not recognize the same site on hFSHR, hence it is unlikely that iPRC3 would recognize ICL3. When expressing these two covalently linked intra-VHH, hormone-induced CRE-dependent activity was strongly inhibited, more than by each VHH individually. Hence, we assume that the interaction of iPRC1-iPRC3 with the receptors could limit the Gαs-receptor interaction, leading to a reduction in CRE-dependent activity. This reduction could non only result from steric hindrance due to the size of the construct that might occlude the G*α*s binding pocket, but also from peculiar receptor conformational changes, improper to an optimal interaction with Gαs, regardless of steric hindrance. Impairment of G*α*s recruitment to the receptor by NR-iPRC3 expression was not as drastic as by iPRC1-iPRC3, suggesting that increasing the size of iPRC3 is not sufficient. In addition, the iPRC1-iPRC3 bivalent decreased the recruitment of Gαs to hFSHR, but the effect on to the LHCGR was less pronouced, further supporting differential conformational effects. However, NR-iPRC3 affected more receptor activity than the corresponding monomers, suggesting that both mechanisms likely co-exist.

iPRC3 recognized equally well active as well as inactive gonadotropin receptors. But overexpression of Gαs strongly inhibited the basal interaction of iPRC3 to LHCGR, but not to hFSHR, which suggested that, in the basal state, LHCGR conformation is suitable to Gαs coupling and activation, and that its affinity for Gαs is higher than for iPRC3. This was not the case of hFSHR. Hence, we considered that this observation reveals the constitutive activity of LHCGR when compared to hFSHR. This difference between the two receptors has already been reported (33, 34), and is confirmed by this study. The higher propensity for constitutive activity of LHCGR receptor may be explained by constant transitions between closed and opened TM3-TM6 ionic lock and weaker TM5-TM6 interactions (21, 49)(50), and may emerge from a conformational landscape that is more dynamic in LHCGR and more constrained in hFSHR (21). The fact that LHCGR transitions explore a more diverse conformational space than hFSHR has recently been inferred from molecular dynamics simulations (51). Hence, the higher constitutive activity of LHCGR may reflect a conformational landscape that allows more frequent sampling of Gαs-compatible states, while iPRC3 would stabilize less active LHCGR conformations (34), possibly by weakening the TM3-TM6 ionic lock.

The combination of iPRC3 with ICL3-directed iPRC1 suggests hFSHR-specific negative allosteric coupling between the iPRC3 epitope and the Gαs-interacting surface of the receptor, while the conformation of LHCGR ICL3 still gives access to Gαs in the presence of the bivalent construct. This is consistent with the fact that ICL3 is the least conserved ICL between the two receptors, and is in agreement with our previous report showing that iPRC1 recognizes active or inactive hFSHR similarly while recognizing active LHCGR more efficiently (14). Hence, our results highlight the need of future structural studies to explore the differences in the allosteric network between the TMs/ ICLs and the Gαs interface during hFSHR and LHCGR activation, beside the microswitches remodeling the position of aminoacids in the inner core that well are conserved, as previously demonstrated (21).

iPRC3 might be used as a sensor to probe the constitutive activity of variants or mutants of gonadotropin receptor encountered in human or assayed in vivo in animal models. More importantly, this VHH is able to inhibit LHCGR constitutive activity, hence acting as an allosteric inverse agonist. Constitutive activating mutations of LHCGR are rare in human, although they are more frequent than activating mutations in hFSHR, and they only affect males (52). They are encountered in some rare cases of precocious puberty appearing during very early infancy (35), affected boys exhibiting Leydig cell hyperplasia and a high level of circulating testosterone despite no immunodetectable LH.

In summary, in this study we characterized an intracellular VHH directed against hFSHR and LHCGR, that attenuates cAMP production, CRE-dependent transcriptional response and LH-induced steroidogenesis. Remarkably, this intra-VHH inhibits the constitutive activity of LHCGR. In future investigations, iPRC3 could help evaluating the status of different receptor mutations observed in reproductive physiology dysfunctions.

### Experimental procedures

All reagents, their references and manufacturer are provided in supplementary **Table S1.**

#### Selection of nanobodies

##### Antigen preparation

Intra-VHH were selected from a phage library constructed after intramuscular immunisation of a llama with a cDNA encoding human hFSHR, LHCGR and TSHR (In-Cell-Art, Nantes, France), as previously described (13). Phage display was carried out on membrane fragments from Human Embryonic Kidney 293 (HEK293A) cells expressing or not hFSHR. Cells were biotinylated at their surface prior to lysis in order to favour the exposure of the intracellular side of the membrane fragments to the phage library, as recently described (15).

##### Phage display

Three rounds of selection were performed on 100 µg of membranes (dry weight) in PBS 7.4, in Nunc Immobilizer Streptavidin C8 strips (Thermo Fisher Scientific, Waltham, MA, USA). Selection wells were either coated with membranes from cells expressing hFSHR or cell membranes without hFSHR as control condition. For the first round, a sample of 10^11^ to 10^12^ phages from the amplified phage library was used. Depletion of non-specific phages was performed on two wells coated with 100 µg of membranes from cells not expressing hFSHR for each condition and for 1 h at room temperature per well. Phages were then incubated on the selection well for 2 h at room temperature. The selection well underwent forty washes in PBS pH 7.4, followed by three 15 min-washes in PBS 0.1 % Tween 20 and three 15 min-washes with PBS pH 7.4. Three more washes and a 15 min-wash were performed in 50 mM Tris pH 8.0, 1 mM CaCl_2_, before phage elution in the latter buffer containing 1 µg/mL bovine trypsin (Sigma-Aldrich, St. Louis, MO, USA), for 15 min at room temperature. TG1 bacterial cells were used for eluted phages amplification.

##### High throughput sequencing

PCRs products obtained from the VHHs of eluted phages in round 3 were inserted into Illumina libraries using the Next Ultra II DNA Library Prep for Illumina, following the manufacturer’s protocol. MiSeq Paired End Next generation sequencing (NGS) was performed at the I2BC Institute (Gif-sur-Yvette, France). Sequences from the beginning of the complementarity-determining region 1 (CDR1) to the end of the CDR3 (CDRs being defined according to the IMGT reference directory) were aligned, clustered using the Hammock algorithm. A cluster was considered as non-specific if its sequence was represented at least 10 times in the control condition.

### Cell culture

HEK293A and Murine Leydig Tumoral Cell (mLTC-1) (53) were respectively cultured in DMEM and RPMI 1640, both with Glutabio and NaHCO_3_ and supplemented with 10% (v/v) fœtal bovine serum, 100 IU/mL penicillin, 0.1 mg/mL streptomycin and incubated at 37°C in a humidified incubator with 5% CO_2_. HEK293A cells were regularly tested for Mycoplasma contamination (Lonza, Switzerland). All reagents were purchased at Eurobio Scientific (Les Ulis, France).

### Cell imaging

HEK293A cells were seeded on glass chambers coated with Poly-L-Lysine (Sigma-Aldrich, St. Louis, MO, USA), and transfected with 0.3 µg plasmid DNA/cm^2^ of intra-VHH-mCherry. Fourty-eight hours after transfection, cells were washed with DMEM w/o phenol red and images were acquired on a ZEISS Axio Observer Z1 using a 40X oil immersion objective and analysed with the ZEN software (Zeiss, Oberkochen, Germany).

### Flow cytometry

To monitor expression, HEK293A cells were transfected with 0.5 ng Flag-tagged hFSHR (54) or 10 ng Flag-tagged human LHCGR (kindly provided by Pr. Aylin Hanyaloglu, Imperial College London, UK) encoding plasmid DNA percm^2^ and 60 ng of VHH-6xHis encoding plasmid DNA per cm^2^. An empty pcDNA3.1 plasmid was transfected as control. Cells were detached following a 1 hour-incubation in Hanks Balanced Salt Solution (HBSS) w/o Ca^2+^ and Mg^2+^, and re-suspended in working buffer (PBS w/o Ca^2+^ and Mg^2+^, 0.5% BSA) 48 h after transfection. Cells were incubated with FcR Blocking Reagent human (1:20, Miltenyi Biotech, Bergisch Gladbach, Germany) for 10 min at 4°C, and with Phycoerythrin-conjugated (PE) anti-FLAG antibody (DYKDDDDK Antibody PE, 1:1000, Miltenyi Biotech, Bergisch Gladbach, Germany) and LIVE/DEAD™ Fixable Violet Dead Cell Stain (1:1000, Invitrogen) for 30 min at 4°C. Cells were washed twice in working buffer before permeabilization using BD Cytofix/Cytoperm™ Fixation/Permeabilization kit (BD Biosciences, Franklin Lakes, NJ, USA) following the manufacturer’s protocol. Allophycocyanin-conjugated (APC) anti-6xHis antibody (His antibody APC, 1:1000, Miltenyi Biotech) was added for 30 min at 4 °C. Following two washes in perm/wash buffer, cells were resuspended in PBS for analysis with the MACSQuant Analyzer 10 Flow cytometer (Miltenyi Biotech, Bergisch Gladbach, Germany). Flow cytometry data were gated by first selecting the main cell population based on forward and side scatter to exclude debris. Doublets were excluded by FSC-A/FSC-H gating. Live cells were selected using a viability dye. Marker-positive populations were then identified based on fluorescence intensity relative to appropriate controls. Gates were confirmed by visual inspection of fluorescence distributions. Cell population abundance was assessed as the percentage of cells within the defined gates relative to total live single cells. Data were analyzed and plotted with the FlowJo software (FlowJo, Ashland, OR, USA). mLTC-1 cells endogenously expressing the LHR, underwent the same procedure, transfecting 90 ng of intra-VHH-6xHis.

### BRET assays

#### Measurement of VHH-receptor interaction

For binding assays, cells were transiently co-transfected using Metafectene Pro (Biontex Laboratories) with plasmids encoding human GPCRs C-terminally fused to the luciferase from the sea pansy *Renilla reniformis:* FLAG-hFSHR-Rluc8, FLAG-LHCGR-Rluc8, V2-Rluc8, V1A-Rluc8, V1B-Rluc8, CXCR4-Rluc8 or PTH1-Rluc8 as BRET donors (0.1 µg plasmid DNA/cm^2^) and increasing quantities of plasmids encoding an intra-VHH C-terminally fused to the Venus GFP-derivated with a G4S linker as BRET acceptor (from 0 to 0.5 µg plasmid DNA/cm^2^). pcDNA3.1 plasmid encoding Venus alone was co-transfected to equilize the quantities of DNA in all cells, in all conditions. Forty-eight hours after transfection, cells were incubated with a solution of 5 µM coelenterazine H (Interchim) diluted in PBS with or without 3.3 nM of recombinant FSH (kindly donated by Merck, Darmstadt, Germany), human LH (Luveris kindly given by Merck) or 100 nM Arginine Vasopressin (AVP) (Toscris Bioscience, Noyal-Châtillon-sur-Seiche, France). Signals were recorded for 20 minutes in a Mithras LB 943 reader (Berthold Technologies GmbH & Co., Wildbad, Germany).

#### Measurement of receptor interaction with Gαs or with β-arrestin 2

HEK293A cells transiently co-transfected with pcDNA3.1 plasmid encoding the FLAG-hFSHR-Rluc8 or LHCGR-Rluc8 (93.75 ng plasmid DNA/cm^2^), plasmid encoding NES-Venus-mGαs (65 ng DNA/ cm^2^) or β-arrestin-2 N-terminally fused to a Ypet, and intra-VHH-6xHis plasmid (1.82 µg of DNA/cm^2^ or 0.19 µg/cm^2^ of the bivalent VHH), using Metafectene Pro following the company’s protocol. Forty-eight hours after transfection, cells were incubated with a solution of 5 µM coelenterazine H diluted in PBS without or with increasing concentrations of recombinant FSH or human LH. Signal were recorded for 1 hour in a Mithras LB 943.

#### Measurement of intracellular cAMP

HEK293A cells transiently co-transfected with pcDNA3.1 plasmid encoding the FLAG-hFSHR-Rluc8 or LHCGR-Rluc8 (from 0 to 300 ng plasmid DNA/cm^2^), together with the NLuc-Epac-VV cAMP sensor kindly provided by Prof. Kirill A. Martemyanov. Cells were incubated with 10 µM Rolipram and 500 µM IBMX (both from Sigma-Aldrich) for 60 minutes, prior to BRET signal acquisition, as described above.

### Quantification of cAMP and of steroids by HTRF

#### Measurement of intracellular cAMP

HEK293A cells were transiently co-transfected with plasmids encoding the human FLAG-hFSHR (0.5 ng plasmid DNA/cm^2^) or the FLAG-LHCGR (5.3 ng of plasmid DNA/cm^2^) and 80 ng of intra-VHH-6xHis plasmid DNA/cm^2^, using Metafectene Pro following the company’s protocol. Forty-eight hours after transfection, cells were starved for 4 h in DMEM free. Cells were detached after a 1-hour incubation in HBSS w/o Ca^2+^ (Eurobio Scientific) at 37°C. Cells were detached and dispatched at 7.500 cells per well, in a 384 well-plate. Then cells were stimulated for 15 min with either 2 µM forskolin (Fsk) (Sigma Aldrich), or with 0.3 nM of recombinant FSH, or with 3.3 nM LH, or with 0.5 µM Isoproterenol (Sigma-Aldrich). Homogeneous time-resolved fluorescence (HTRF) experiments were achieved using the cAMP Gs dynamic kit from Cisbio (Waltham, Massachusetts, USA), following the manufacturer’s intructions. After successive addition of the HTRF sensors, platse were incubated for 1 h at room temperature. Fluorescence measurement was then performed with a TriStar² LB 942 Multimode Microplate Reader (Berthold Technologies 242 GmbH & Co., Wildbad, Germany).

#### Measurements of extracellular cAMP and steroids

mLTC-1 cells were transfected with 82 ng of intra-VHH-6xHis plasmid DNA/cm^2^, and after 24 hours of transfection, cells were starved using non-supplemented RPMI for 17 hours. Cells were then stimulated with 0.1 nM of LH for 3 hours at 37°C in 5% of CO_2_. In the diluted culture media, cAMP and steroids were measured by HTRF following the manufacturer instructions (cAMP Gs dynamic kit, Progesterone kit, Testosterone Kit of Cisbio). The fluorescence was measured as above.

### Quantification of CRE-dependent activity

HEK293A cells were co-transfected using Metafectene Pro, with a pcDNA3.1 plasmid encoding the FLAG-LHCGR or FLAG-hFSHR (62.5 ng plasmid DNA/cm^2^), 0.5 µg of intra-VHH-6xHis plasmid DNA/cm^2^ and 0.15 µg of pSOM-Luc plasmid DNA/cm^2^, a plasmid that expresses the firefly luciferase reporter gene under the control of the cAMP Responsive Element (CRE) of the somatostatin gene promoter (55). mLTC-1 cells were co-transfected with 0.3 µg of pSOM-Luc plasmid DNA/cm^2^ and 0.5 µg of intra-VHH-6xHis plasmid DNA/cm^2^ (or 0.19 µg/cm^2^ of the bivalent VHH). After 48 hours, HEK293A and mLTC-1 cells were stimulated with 3.3 nM of FSH and 0.1 nM of LH respectively, for 6 hours at 37°C. Then, supernatants were discarded, the Bright-Glo Luciferase assay substrate (Promega, Madison, WI, USA) was added, and the emitted light was measured using a Mithras LB 943 plate reader.

### Data analysis

For interaction assay by BRET, the 540 nm / 480 nm ratio was calculated and all the values were normalized with a non-relevant intra-VHH (NR) (13). The data were fitted with GraphPad Prism 5.0, using One site-specific binding with Hill slope with the equation: 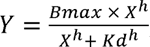, the h value corresponding to the Hill slope being shared by all data sets. The Bmax was calculated for each experiment and the statistical analysis was done on the Bmax values. In all BRET experiments, an exclusion criterion was applied when the NR control did not match the pcDNA3 control.

For cAMP, progesterone and testosterone measurement by HTRF, the 665 nm/620 nm ratio was calculated and the results were expressed as percentage of the maximal response to the ligand, calculated in the absence of VHH (empty pcDNA3.1). For cAMP accumulation assay, data were normalized to forskolin-induced cAMP accumulation to handle variations from batch to batch.

For CRE activity, values (RLU) were expressed as percentage of the maximal response obtained in the absence of VHH.

For the recruitment of miniGs and β-arrestin 2, the 540 nm / 480 nm ratio was calculated and the area under the curve (AUC) was normalized on the percentage of the maximal response obtained with the empty vector (EV).

For competition of iPRC3 with the Gαs protein by BRET, the 540 nm / 480 nm ratio was calculated and all the values were normalized with the signal obtained with EV.

For measuring constitutive cAMP by BRET, the 480 nm / 540 nm ratio was calculated and all the values were normalized with the signals obtained with cells transfected with EV.

### Statistics

Data were analyzed and plotted using Graphpad Prism 10 (Graphpad Software Inc., San Diego, CA, USA). All experiments have been done at least four times, each time in triplicates. The mean of a triplicate is represented by one point ± S.D. All data were analysed with the pairwise Mann-Whitney test done by GraphPad Prism 5.0 (San Diego, CA, USA).

Statistical tests applied to the different experiments are described in **Supplementary Table S2**. Differences among means were considered significant at P < 0.05.

## Data availability

The nucleotide and protein sequence of iPRC3 that support the findings of this study are openly available in GenBank with accession ID XXX. The complete set of NGS data from the phage display is on open access at the <u>European Nucleotide Archive</u>, with accession number PRJEB123310. The numerical source data of all graphs as well as all other data supporting the findings of this study are available from the corresponding author upon request.

## Supporting information

This article contains supporting information

## Acknowledgments

The authors would like to acknowledge the Merck company for kindly providing purified Luveris (LH) and recombinant human FSH (Gonal-f). We are also indebted to Yves Combarnous and Danièle Klett for helpful discussions and valuable technical advice. We also thank Nicolas Azzopardi for helping in handling BRETportR for BRET data analysis.

## Authors contribution

CG, PR: Formal analysis, methodology, writing original draft, investigation. PC: Conceptualization, funding acquisition, supervision, project administrative, writing, review & editing, GB: conceptualization, methodology, writing, review & editing. ER: Funding acquisition, review & editing. VJ, OV, FJ-A, TB, BP: methodology and input in review & editing.

## Abbreviations

AVP: Arginine-vasopressin;
BRET: Bioluminescence resonance energy transfer;
CDR: Complementarity-Determining Region;
CRE: cAMP-responsive element;
CREB: cAMP-responsive element-binding protein;
DMEM: Dulbecco’s Modified Eagle Medium;
hFSHR: human Follicle-stimulating hormone receptor;
EV: empty vector;
GPCR: G protein-coupled receptor;
GRK: G protein-coupled receptor kinase;
HEK293A: Human Embryonic Kidney 293;
HTRF: Homogeneous time-resolved fluorescence;
IBMX: 3-isobutyl-1-méthylxanthine;
ICL: intracellular loop;
LHCGR: Luteinizing hormone/choriogonadotropin receptor;
Mini-Gs protein: minimal engineered GTPase domain of the Gα subunit;
mLTC-1: mouse Leydig Tumoral cells;
NGS: Next-generation sequencing;
NR: non-relevant intra-VHH;
pFSH: porcine follicle-stimulating hormone;
PKA: cAMP-dependent protein kinase;
PTH1: Parathyroid hormone receptor;
RLU: relative light units;
RLuc8: luciferase from the sea pansy Renilla reniformis;
RPMI: Roswell Park Memorial Institute Medium;
Ypet: yellow fluorescent protein derived from Aequorea victoria

## References

1. Heukers, R., De Groof, T. W. M., and Smit, M. J. (2019) Nanobodies detecting and modulating GPCRs outside in and inside out. Curr. Opin. Cell Biol. 57, 115–122

2. Wacker, D., Stevens, R. C., and Roth, B. L. (2017) How Ligands Illuminate GPCR Molecular Pharmacology. Cell. 170, 414–427

3. Manglik, A., Kobilka, B. K., and Steyaert, J. (2017) Nanobodies to Study G Protein–Coupled Receptor Structure and Function. Annu. Rev. Pharmacol. Toxicol. 57, 19–37

4. Yang, D., Zhou, Q., Labroska, V., Qin, S., Darbalaei, S., Wu, Y., Yuliantie, E., Xie, L., Tao, H., Cheng, J., Liu, Q., Zhao, S., Shui, W., Jiang, Y., and Wang, M.-W. (2021) Signal Transduct. Target. Ther. 6, 7

5. Laeremans, T., Sands, Z. A., Claes, P., De Blieck, A., De Cesco, S., Triest, S., Busch, A., Felix, D., Kumar, A., Jaakola, V.-P., and Menet, C. (2022) Accelerating GPCR Drug Discovery With Conformation-Stabilizing VHHs. Front. Mol. Biosci. 9, 863099

6. Hamers-Casterman, C., Atarhouch, T., Muyldermans, S., Robinson, G., Hammers, C., Songa, E. B., Bendahman, N., and Hammers, R. (1993) Naturally occurring antibodies devoid of light chains. Nature. 363, 446–448

7. Vu, K. B., Ghahroudi, M. A., Wyns, L., and Muyldermans, S. (1997) Comparison of llama VH sequences from conventional and heavy chain antibodies. Mol. Immunol. 34, 1121–1131

8. Stijlemans, B., Conrath, K., Cortez-Retamozo, V., Van Xong, H., Wyns, L., Senter, P., Revets, H., De Baetselier, P., Muyldermans, S., and Magez, S. (2004) Efficient Targeting of Conserved Cryptic Epitopes of Infectious Agents by Single Domain Antibodies. J. Biol. Chem. 279, 1256–1261

9. Irannejad, R., Tomshine, J. C., Tomshine, J. R., Chevalier, M., Mahoney, J. P., Steyaert, J., Rasmussen, S. G. F., Sunahara, R. K., El-Samad, H., Huang, B., and von Zastrow, M. (2013) Conformational biosensors reveal GPCR signalling from endosomes. Nature. 495, 534–538

10. Stoeber, M., Jullié, D., Lobingier, B. T., Laeremans, T., Steyaert, J., Schiller, P. W., Manglik, A., and von Zastrow, M. (2018) A Genetically Encoded Biosensor Reveals Location Bias of Opioid Drug Action. Neuron. 98, 963–976.e5

11. Raynaud, P., Gauthier, C., Jugnarain, V., Jean-Alphonse, F., Reiter, E., Bruneau, G., and Crépieux, P. (2022) Intracellular VHHs to monitor and modulate GPCR signaling. Front. Endocrinol. 13, 1048601

12. Staus, D. P., Wingler, L. M., Strachan, R. T., Rasmussen, S. G. F., Pardon, E., Ahn, S., Steyaert, J., Kobilka, B. K., and Lefkowitz, R. J. (2014) Regulation of β2-adrenergic receptor function by conformationally selective single-domain intrabodies. Mol. Pharmacol. 85, 472–481

13. Raynaud, P., Jugnarain, V., Vaugrente, O., Vallet, A., Boulo, T., Gauthier, C., Inoue, A., Sibille, N., Gauthier, C., Jean-Alphonse, F., Reiter, E., Crépieux, P., and Bruneau, G. (2024) A single-domain intrabody targeting the follicle-stimulating hormone receptor impacts FSH-induced G protein-dependent signalling. FEBS Lett. 598, 220–232

14. Gauthier, C., Raynaud, P., Jean-Alphonse, F., Vallet, A., Vaugrente, O., Jugnarain, V., Boulo, T., Gauthier, C., Reiter, E., Bruneau, G., and Crépieux, P. (2024) An intracellular VHH targeting the Luteinizing Hormone receptor modulates G protein-dependent signaling and steroidogenesis. Mol. Cell. Endocrinol. 589, 112235

15. Raynaud, P., Gourdon, J., Jugnarain, V., Jean-Alphonse, F., Berthet, L., Moreau, V., Weckel, C., Vaugrente, O., Gauthier, C., Vallet, A., Yvinec, R., Anujan, P., Naquin, D., Boulo, T., Pichon, J., Gauthier, C., Klett, D., Combarnous, Y., Sibille, N., Hanyaloglu, A., Reiter, E., Bruneau, G., and Crépieux, P. (2026) A single domain intrabody biases the follicle-stimulating hormone receptor subcellular trafficking. Commun. Biol. 10.1038/s42003-026-11015-z

16. Santi, D., Crépieux, P., Reiter, E., Spaggiari, G., Brigante, G., Casarini, L., Rochira, V., and Simoni, M. (2020) Follicle-Stimulating Hormone (FSH) Action on Spermatogenesis: A Focus on Physiological and Therapeutic Roles. J. Clin. Med. 9, 1014

17. Vegetti, W., and Alagna, F. (2006) FSH and folliculogenesis: from physiology to ovarian stimulation. Reprod. Biomed. Online. 12, 684–694

18. Ascoli, M., Fanelli, F., and Segaloff, D. L. (2002) The Lutropin/Choriogonadotropin Receptor, A 2002 Perspective. Endocr. Rev. 23, 141–174

19. Haldar, S., Agrawal, H., Saha, S., Straughn, A. R., Roy, P., and Kakar, S. S. (2022) Overview of follicle stimulating hormone and its receptors in reproduction and in stem cells and cancer stem cells. Int. J. Biol. Sci. 18, 675–692

20. Jiang, X., Dias, J. A., and He, X. (2014) Structural biology of glycoprotein hormones and their receptors: Insights to signaling. Mol. Cell. Endocrinol. 382, 424–451

21. Duan, J., Xu, P., Zhang, H., Luan, X., Yang, J., He, X., Mao, C., Shen, D.-D., Ji, Y., Cheng, X., Jiang, H., Jiang, Y., Zhang, S., Zhang, Y., and Xu, H. E. (2023) Mechanism of hormone and allosteric agonist mediated activation of follicle stimulating hormone receptor. Nat. Commun. 14, 519

22. Duan, J., Xu, P., Cheng, X., Mao, C., Croll, T., He, X., Shi, J., Luan, X., Yin, W., You, E., Liu, Q., Zhang, S., Jiang, H., Zhang, Y., Jiang, Y., and Xu, H. E. (2021) Structures of full-length glycoprotein hormone receptor signalling complexes. Nature. 598, 688–692

23. Landomiel, F., De Pascali, F., Raynaud, P., Jean-Alphonse, F., Yvinec, R., Pellissier, L. P., Bozon, V., Bruneau, G., Crépieux, P., Poupon, A., and Reiter, E. (2019) Biased Signaling and Allosteric Modulation at the FSHR. Front. Endocrinol. 10, 148

24. Heitzler, D., Durand, G., Gallay, N., Rizk, A., Ahn, S., Kim, J., Violin, J. D., Dupuy, L., Gauthier, C., Piketty, V., Crépieux, P., Poupon, A., Clément, F., Fages, F., Lefkowitz, R. J., and Reiter, E. (2012) Competing G protein-coupled receptor kinases balance G protein and β-arrestin signaling. Mol. Syst. Biol. 8, 590

25. Lazari, M. F., Liu, X., Nakamura, K., Benovic, J. L., and Ascoli, M. (1999) Role of G protein-coupled receptor kinases on the agonist-induced phosphorylation and internalization of the follitropin receptor. Mol. Endocrinol. 13, 866–878

26. Kara, E., Crépieux, P., Gauthier, C., Martinat, N., Piketty, V., Guillou, F., and Reiter, E. (2006) A phosphorylation cluster of five serine and threonine residues in the C-terminus of the follicle-stimulating hormone receptor is important for desensitization but not for beta-arrestin-mediated ERK activation. Mol. Endocrinol. Baltim. Md. 20, 3014–3026

27. Dufau, M. L., Tsuruhara, T., Horner, K. A., Podesta, E., and Catt, K. J. (1977) Intermediate role of adenosine 3’:5’-cyclic monophosphate and protein kinase during gonadotropin-induced steroidogenesis in testicular interstitial cells. Proc. Natl. Acad. Sci. U. S. A. 74, 3419–3423

28. Ulloa-Aguirre, A., Reiter, E., and Crépieux, P. (2018) FSH Receptor Signaling: Complexity of Interactions and Signal Diversity. Endocrinology. 159, 3020–3035

29. Costa, T., and Herz, A. (1989) Antagonists with negative intrinsic activity at delta opioid receptors coupled to GTP-binding proteins. Proc. Natl. Acad. Sci. U. S. A. 86, 7321–7325

30. Meye, F. J., Ramakers, G. M. J., and Adan, R. a. H. (2014) The vital role of constitutive GPCR activity in the mesolimbic dopamine system. Transl. Psychiatry. 4, e361

31. Seifert, R., and Wenzel-Seifert, K. (2002) Constitutive activity of G-protein-coupled receptors: cause of disease and common property of wild-type receptors. Naunyn. Schmiedebergs Arch. Pharmacol. 366, 381–416

32. Tao, Y. (2008) Constitutive activation of G protein-coupled receptors and diseases: Insights into mechanisms of activation and therapeutics. Pharmacol. Ther. 120, 129–148

33. Cetani, F., Tonacchera, M., and Vassart, G. (1996) Differential effects of NaCl concentration on the constitutive activity of the thyrotropin and the luteinizing hormone/chorionic gonadotropin receptors. FEBS Lett. 378, 27–31

34. Zhang, M., Tao, Y.-X., Ryan, G. L., Feng, X., Fanelli, F., and Segaloff, D. L. (2007) Intrinsic Differences in the Response of the Human Lutropin Receptor Versus the Human Follitropin Receptor to Activating Mutations. J. Biol. Chem. 282, 25527–25539

35. Ulloa-Aguirre, A., Reiter, E., Bousfield, G., Dias, J. A., and Huhtaniemi, I. (2014) Constitutive Activity in Gonadotropin Receptors. in Advances in Pharmacology, pp. 37–80, Elsevier, 70, 37–80

36. Peltoketo, H., Strauss, L., Karjalainen, R., Zhang, M., Stamp, G. W., Segaloff, D. L., Poutanen, M., and Huhtaniemi, I. T. (2010) Female mice expressing constitutively active mutants of FSH receptor present with a phenotype of premature follicle depletion and estrogen excess. Endocrinology. 151, 1872–1883

37. Montanelli, L., Delbaere, A., Di Carlo, C., Nappi, C., Smits, G., Vassart, G., and Costagliola, S. (2004) A mutation in the follicle-stimulating hormone receptor as a cause of familial spontaneous ovarian hyperstimulation syndrome. J. Clin. Endocrinol. Metab. 89, 1255–1258

38. Smits, G., Campillo, M., Govaerts, C., Janssens, V., Richter, C., Vassart, G., Pardo, L., and Costagliola, S. (2003) Glycoprotein hormone receptors: determinants in leucine-rich repeats responsible for ligand specificity. EMBO J. 22, 2692–2703

39. Vasseur, C., Rodien, P., Beau, I., Desroches, A., Gérard, C., de Poncheville, L., Chaplot, S., Savagner, F., Croué, A., Mathieu, E., Lahlou, N., Descamps, P., and Misrahi, M. (2003) A chorionic gonadotropin-sensitive mutation in the follicle-stimulating hormone receptor as a cause of familial gestational spontaneous ovarian hyperstimulation syndrome. N. Engl. J. Med. 349, 753–759

40. Payne, A. H., and Hales, D. B. (2004) Overview of Steroidogenic Enzymes in the Pathway from Cholesterol to Active Steroid Hormones. Endocr. Rev. 25, 947–970

41. Riccetti, L., De Pascali, F., Gilioli, L., Potì, F., Giva, L. B., Marino, M., Tagliavini, S., Trenti, T., Fanelli, F., Mezzullo, M., Pagotto, U., Simoni, M., and Casarini, L. (2017) Human LH and hCG stimulate differently the early signalling pathways but result in equal testosterone synthesis in mouse Leydig cells in vitro. Reprod. Biol. Endocrinol. 15, 2

42. Auger, A. P. (2003) Sex Differences in the Developing Brain: Crossroads in the Phosphorylation of cAMP Response Element Binding Protein. J. Neuroendocrinol. 15, 622–627

43. Shaywitz, A. J., and Greenberg, M. E. (1999) CREB: a stimulus-induced transcription factor activated by a diverse array of extracellular signals. Annu. Rev. Biochem. 68, 821–861

44. Herrlich, A., Kühn, B., Grosse, R., Schmid, A., Schultz, G., and Gudermann, T. (1996) Involvement of Gs and Gi proteins in dual coupling of the luteinizing hormone receptor to adenylyl cyclase and phospholipase C. J. Biol. Chem. 271, 16764–16772

45. Li, G., Jiang, Q., and Xu, K. (2019) CREB family: A significant role in liver fibrosis. Biochimie. 163, 94–100

46. Haldar, S., Agrawal, H., Saha, S., Straughn, A. R., Roy, P., and Kakar, S. S. (2022) Overview of follicle stimulating hormone and its receptors in reproduction and in stem cells and cancer stem cells. Int. J. Biol. Sci. 18, 675–692

47. Xu, W., Zhu, Q., Liu, S., Dai, X., Zhang, B., Gao, C., Gao, L., Liu, J., and Cui, Y. (2018) Calretinin Participates in Regulating Steroidogenesis by PLC-Ca2+-PKC Pathway in Leydig Cells. Sci. Rep. 8, 7403

48. Casarini, L., Santi, D., Brigante, G., and Simoni, M. (2018) Two Hormones for One Receptor: Evolution, Biochemistry, Actions, and Pathophysiology of LH and hCG. Endocr. Rev. 39, 549–592

49. Angelova, K., Fanelli, F., and Puett, D. (2002) A model for constitutive lutropin receptor activation based on molecular simulation and engineered mutations in transmembrane helices 6 and 7. J. Biol. Chem. 277, 32202–32213

50. Kudo, M., Osuga, Y., Kobilka, B. K., and Hsueh, A. J. W. (1996) Transmembrane Regions V and VI of the Human Luteinizing Hormone Receptor Are Required for Constitutive Activation by a Mutation in the Third Intracellular Loop. J. Biol. Chem. 271, 22470–22478

51. Jardón-Valadez, E., and Ulloa-Aguirre, A. (2024) Tracking conformational transitions of the gonadotropin hormone receptors in a bilayer of (SDPC) poly-unsaturated lipids from all-atom molecular dynamics simulations. PLOS Comput. Biol. 20, e1011415

52. Themmen, A.P., and Huhtaniemi, I. T. (2000) Mutations of gonadotropins and gonadotropin receptors: elucidating the physiology and pathophysiology of pituitary-gonadal function. Endocr. Rev. 21, 551–583

53. Rebois, R. V. (1982) Establishment of gonadotropin-responsive murine leydig tumor cell line. J. Cell Biol. 94, 70–76

54. Tranchant, T., Durand, G., Gauthier, C., Crépieux, P., Ulloa-Aguirre, A., Royère, D., and Reiter, E. (2011) Preferential β-arrestin signalling at low receptor density revealed by functional characterization of the human FSH receptor A189 V mutation. Mol. Cell. Endocrinol. 331, 109–118

55. Leonard, J., Peers, B., Johnson, T., Ferreri, K., Lee, S., and Montminy, M. R. (1993) Characterization of somatostatin transactivating factor-1, a novel homeobox factor that stimulates somatostatin expression in pancreatic islet cells. Mol. Endocrinol. 7, 1275–1283

