## Supplementary material for "Functional characterization of an intracellular single domain antibody that discrimates gonadotropin receptor constitutive activity": Fig S1 to S5; Tables S1 and S2

### Supplementary Material of Gauthier, Raynaud *et al*.

#### *Supplementary Figures*

- Figure S1, related to all Figures. iPRC3, irrelevant NR intra-VHH and receptor expression in HEK293A cells
- Figure S2, related to Figure 3. iPRC3 does not affect isoproterenol-induced cAMP production
- Figure S3, related to Figures 4A and 4B. Compatible iPRC3 and iPRC1 interaction with FSHR
- Figure S4, related to Figure 4C and 4D. Recruitment of mG$\alpha$s to FSH and LHR is differentially impaired by expression of the iPRC1-iPRC3 bivalent
- Figure S5, related to Figure 5. Effect of iPRC3 on receptor-G$\alpha$s interaction and comparison of the constitutive activity of FSHR and LHCGR constitutive activity.

#### *Supplementary Tables*

- Table S1. References of the reagents
- Table S2. Table of the statistics used in this paper

#### *Supplementary References, related to Table S1*

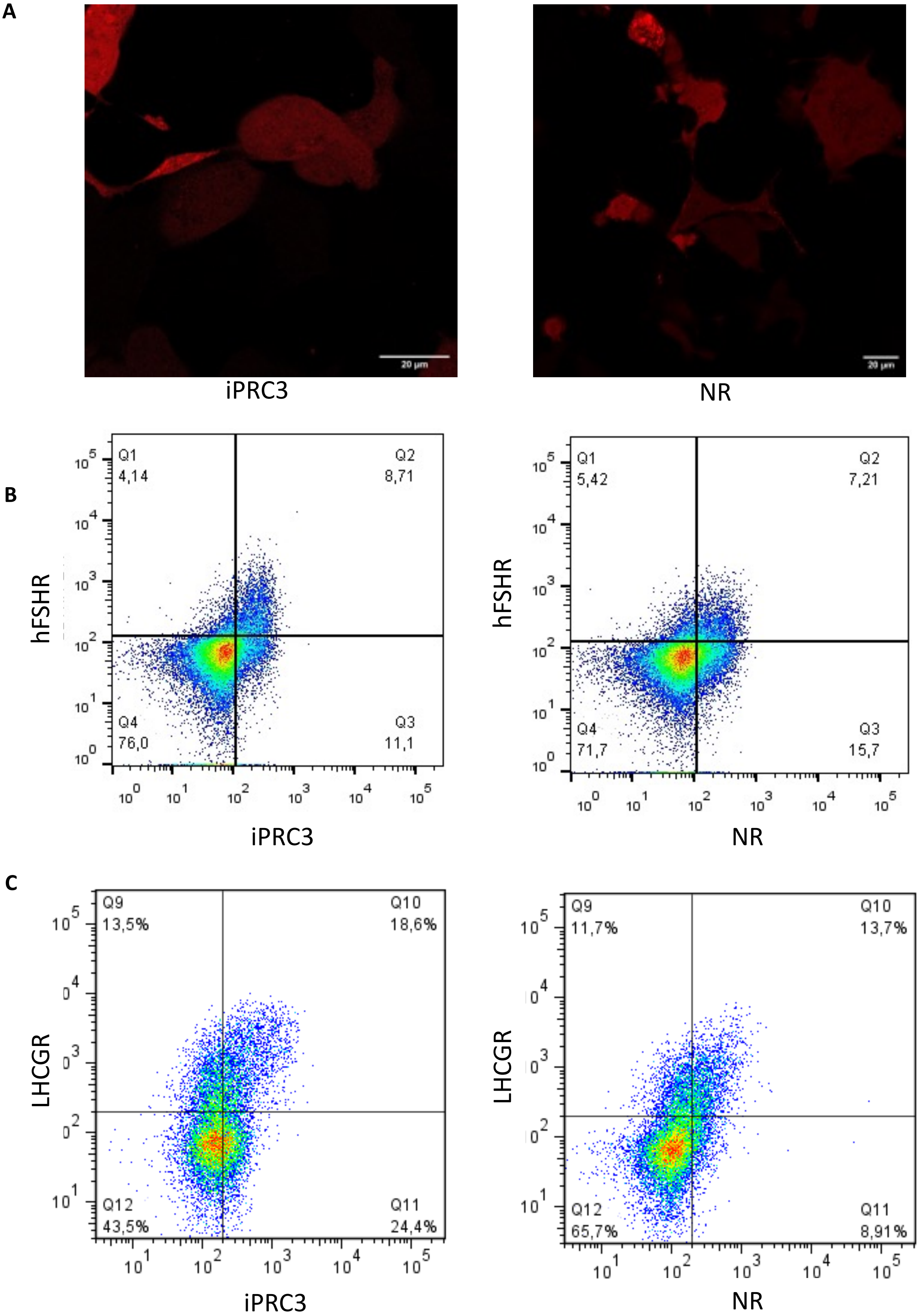

**Figure S1, related to all Figures. iPRC3, irrelevant NR intra-VHH and receptor expression in HEK293A cells**. *A*, Representative images of confocal microscopy showing iPRC3-mCherry (left) or the irrelevant intra-VHH NR-mCherry (right) transiently expressed in HEK293A cells. *B*, Flow cytometry showing the population of cells expressing the FLAG-FSHR or *C*, FLAG-LHCGR, and either iPRC3-6xHis (left) or NR-6xHis (right).

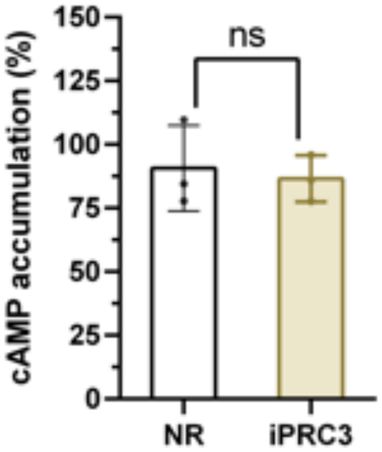

**Figure S2, related to Figure 3. iPRC3 does not affect isoproterenol-induced cAMP production.** Total cAMP production measured by HTRF in HEK293 cells endogenously expressing β2-adrenoceptor and transiently expressing iPRC3 or NR. Results represent the means of the maximum response in the presence of hormone, ± SD (N=3).

24

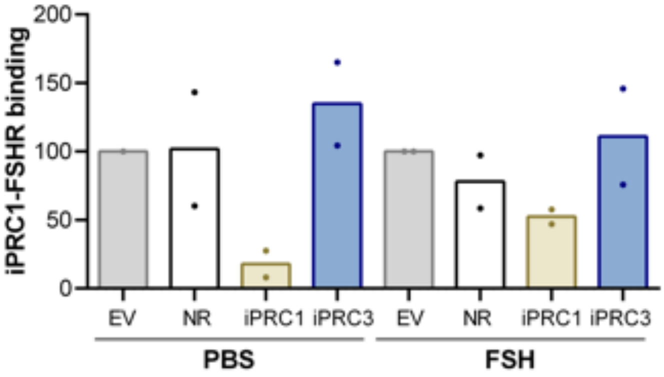

**Figure S3, related to Figures 4A and 4B. Compatible interaction of iPRC1 and iPRC3 to FSHR.** The binding of iPRC1-Venus to FSHR-RLuc8 was measured by BRET normalized on VHH-Venus expression, in the presence of His-tagged competing VHH, or with NR or with empty vector (EV), as indicated. Cells were stimulated for 15 minutes, with 3.3 nM FSH or left unstimulated (N=2).

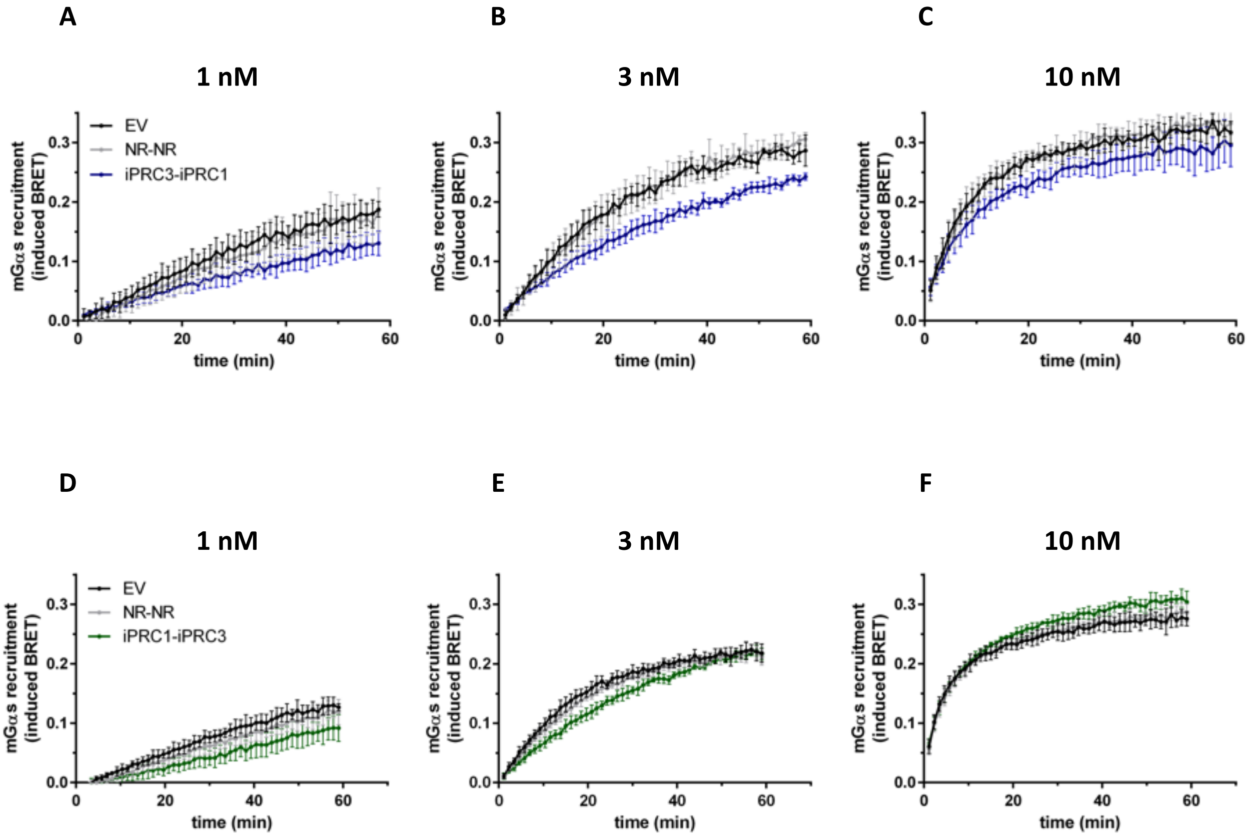

**Figure S4, related to Figure 4C and 4D. Recruitment of mG$\alpha$s to FSH and LHR is differentially impaired by expression of the iPRC1-iPRC3 bivalent.** *A, B, C,* **R**ecruitment of mini-G$\alpha$s to FSHR or *C, D, E*, to LHCGR, in conditions where biparatopic VHH were expressed. Cells were stimulated with the indicated concentrations of FSH or LH, respectively. Results represent induced BRET signals and are expressed as the means $\pm$ SD (N=4).

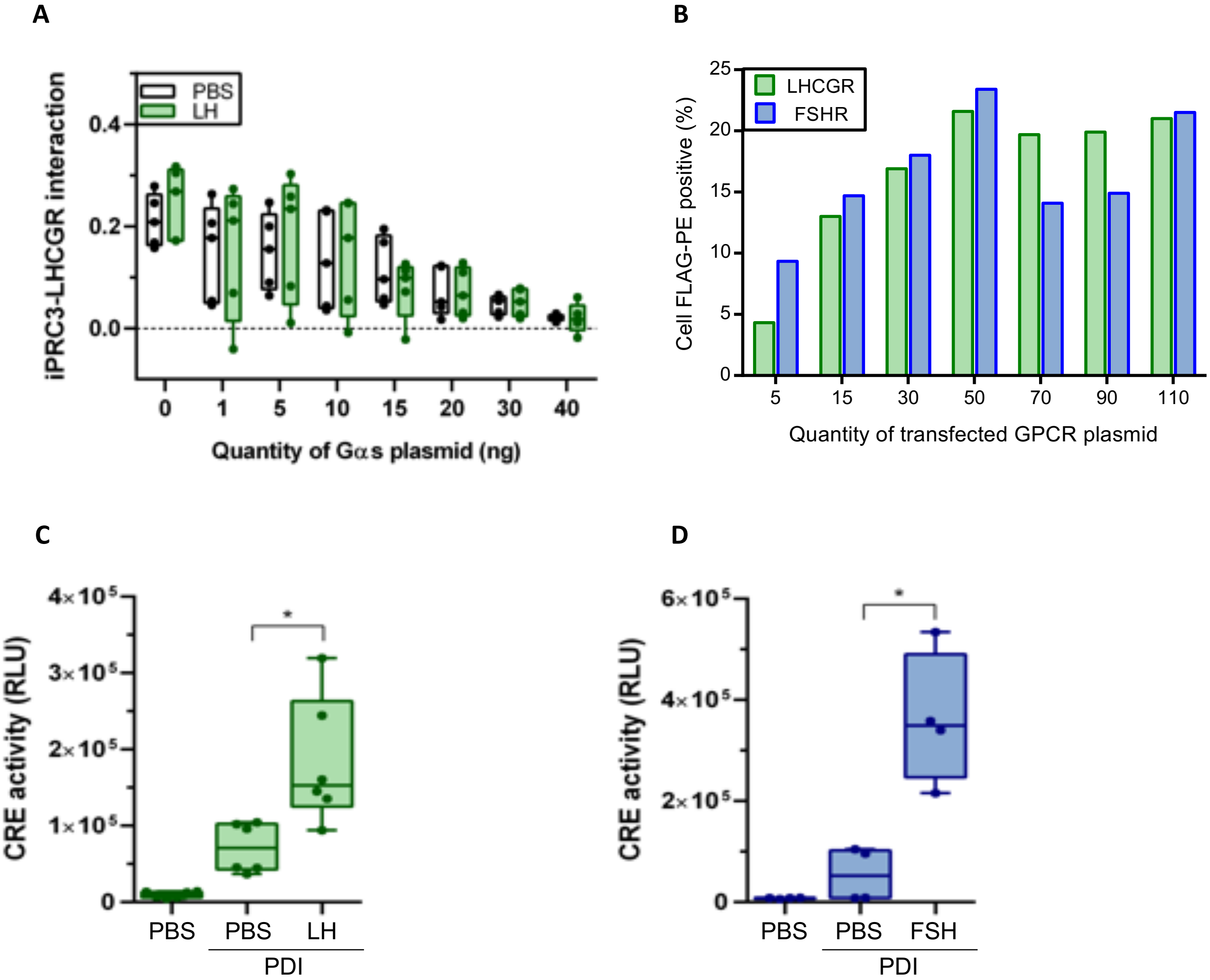

**Figure S5, related to Figure 5. Effect of iPRC3 on receptor-G$\alpha$s interaction and comparison of the constitutive activity of FSHR and LHCGR constitutive activity.** *A***,** iPRC3-LHCGR interaction was measured in the presence of increasing quantities of plasmid encoding Gs. Results represent the means +/- SD of normalized BRET ratios (N=5). *B*, Quantities of FSHR or LHCGR at the plasma membrane estimated by flow cytometry. Results are expressed as percent of fluorescent, PE-positive cells among all cells. *C*, Basal cAMP production was measured by BRET in HEK293 cells transiently expressing increasing quantities of FSHR and LHCGR. Cells were untreated or incubated for 1 hour with 500 µM of IBMX and 10 µM of Rolipram (N=4). Effect of phosphodiesterase inhibitors on the basal and *C*, LH or *D*, FSH-induced CRE-dependent activity. Cells were stimulated as above. Results are expressed as means RLU ± SD (N=5).

### ***Supplementary Tables***

**Table S1. References of the reagents.** Numbers in the column ‘Reference or Sources’ correspond to references found in the main text

| Reagent/ Resource | Reference or Source | Identifier or Catalog number |
| --- | --- | --- |
| ***Experimental models*** | | |
| HEK293A cells | Thermo Fisher Scientific (Waltham, MA, USA) | R70507 |
| mLTC-1 | (53) | N/A |
| ***Recombinant DNA*** | | |
| pcDNA3.1 | Invitrogen (Waltham, MA, USA) | V79020 |
| pcDNA3.1-Venus | (13) | N/A |
| pcDNA3.1-FLAG-human FSHR | (54) | N/A |
| pcDNA3.1-FLAG-LHCGR | Aylin Hanyaloglu, Imperial College, London | N/A |
| pcDNA3.1-FLAG-human FSHR- RLuc8 | De Pascali *et al.,* 2021 | N/A |
| pcDNA3.1-FLAG-human V1A-RLuc8 | Faklaris *et al.* 2015 | N/A |
| pcDNA3.1-FLAG-human V1B-RLuc8 | Lucie Pellissier, Univ Tours, France | N/A |
| pcDNA3.1-FLAG-human LHCGHR-RLuc8 | Jonas *et al.,* 2015 | N/A |
| pcDNA3.1-FLAG-human V2-RLuc8 | Armstrong *et al.,* 2013 | N/A |
| pcDNA3.1-FLAG-human PTH1-RLuc8 | Vilardaga *et al.,* 2001 | N/A |
| pcDNA3.1-FLAG-human β2-adrenoceptor | Marion *et al*., 2006 | N/A |
| pcDNA3.1-FLAG-human CXCR4-RLuc8 | Univ of Missouri-Rolla, USA | N/A |
| pcDNA3-iPRC3-G4S-Venus | This work | N/A |
| pcDNA3-NR-G4S-Venus | (13) | N/A |
| pcDNA3-iPRC3-6xHis | This work | N/A |
| pcDNA3-NR-6xHis | (13) | N/A |
| pcDNA3-iPRC3-G4S-mCherry | This work | N/A |
| pcDNA3-NR-G4S-mCherry | This work | N/A |
| pcDNA3-human G$\alpha$s | Daniel Altschuler, Univ Pittsburgh, USA | N/A |
| pcDNA3-NES-Venus-mini-G$\alpha$s | Wan *et al*., 2018 | N/A |
| pcDNA3-yPet-human βarrestin 2 | Mark Scott, Cochin Institute, Paris, France | N/A |
| pcDNA3.1-Nluc-EPAC-VV | Kirill A. Martemyanov, The Scripps Res. Instit., Florida, USA | N/A |
| pSOM-Luc | (54) | N/A |
| ***Antibodies*** | | |
| Anti-DYKDDDDK, PE-conjugated | Milteny Biotech (Bergish Gladbach, Germany) | RRID: AB_2928621 |
| Anti-His x6, APC-conjugated | Milteny Biotech (Bergish Gladbach, Germany) | RRID:AB_2747411 |
| ***Chemicals, enzymes and other reagents*** | | |
| human FSH Gonal-f | Merck (Darmstadt, Germany) | 13.6 UI/ µg |
| human LH Luveris | Merck (Darmstadt, Germany) | 25.9 UI/ µg |
| Isoproterenol | Sigma-Aldrich (St. Louis, MO, USA) | I6504 |
| AVP | Tocris Bioscience (Noyal-Châtillon-sur-Seiche, France) | 2935/1 |
| SDF1$\alpha$ | Thermo Fisher Scientific (Waltham, MA, USA) | 300-28A |
| PTH | Bachem (Bubendiorf, Switzerland | H-4835 |
| Forskolin | Sigma-Aldrich (St. Louis, MO, USA) | F6886 |
| IBMX | Sigma-Aldrich (St. Louis, MO, USA) | I5879 |
| Rolipram | Sigma-Aldrich (St. Louis, MO, USA) | R6520 |
| BSA | Sigma-Aldrich (St. Louis, MO, USA) | A7906 |
| Tween-20 | Thermo Fisher Scientific (Waltham, MA, USA) | M12247 |
| Tris | MP Biomedicals (Irvine, CA, USA) | 819623 |
| Saccharose | Sigma-Aldrich (St. Louis, MO, USA) | 2003349 |
| Ca2+/ Mg2+-free PBS | Eurobio Scientific (Les Ulis, France) | CS1PBS01-01 |
| Bovine trypsin | Eurobio Scientific (Les Ulis, France) | CEZTDA00 0U |
| Coelenterazine H | Interchim (Montluçon, France) | R3078C |
| DMEM | Eurobio Scientific (Les Ulis, France) | CM1DME68 01 |
| RPMI 1640 | Eurobio Scientific (Les Ulis, France) | CM1RPM00 01 |
| Fetal bovine serum | Eurobio Scientific (Les Ulis, France) | CVFSVF00 01 |
| Penicillin/ Streptomycin | Eurobio Scientific (Les Ulis, France) | 15140-122 |
| Glutabio | Eurobio Scientific (Les Ulis, France) | CSTGLU01-0U |
| Metafectene Pro transfection reagent | Biontex Laboratories | T040-5.0 |
| Poly-L-Lysine | Sigma-Aldrich | P7280 |
| HBSS w/o $Ca^{2+}$ $Mg^{2+}$ | Life Technologies | 14175095 |
| FcR Blocking Reagent human | Miltenyi Biotech | 130-059-901 |
| LIVE/DEAD™ Fixable Violet Dead Cell Stain | Invitrogen | L23105 |
| ***Softwares*** | | |
| ZEN | Zeiss | N/A |
| FlowJo 7.6.3 | FlowJo | www.flowjo.com |
| GraphPad Prism 11 | GraphPad Software Inc. | www.graphpad.com |
| ***Others*** | | |
| cAMP Gs dynamic kit | Cisbio (Waltham, MA, USA) | 62AM4PEB |
| Progesterone kit | Cisbio (Waltham, MA, USA) | 6FPROPEG |
| Testosterone kit | Cisbio (Waltham, MA, USA) | 64TESPEG |
| Cytofix/Cytoperm™ Fixation/Permeabilization kit | BD Biosciences | 554714 |
| Bright-Glo Luciferase Assay substrate | Promega (Madison, WI, USA) | E2620 |
| MycoAlert Mycoplasma Detection kit | Lonza (Basel, Switzerland) | LT07-318 |
| *E. coli* TG1 bacteria | Lucigen | 60502-2 |
| ***Devices*** | | |
| Immobilizer Streptavidin C8 strips | (Thermo Fisher Scientific, Waltham, MA, USA) | 436022 |
| Mithras LB 943 plate reader | Berthold Technologies GmbH & Co (Wildbad, Germany) | N/A |
| TriStar$^2$ LB 942 Multimode Microplate Reader | Berthold Technologies GmbH & Co (Wildbad, Germany) | N/A |
| MACSQuant10 | Milteny Biotech (Bergish Gladbach, Germany) | |
| Zeiss AxioObserver Z1 (40X oil immersion objective) | Carl Zeiss AG (Oberkochen, Germany) | N/A |

**Table S2. Statistics Table**

| | Comparison A vs B | $\alpha$ level | Direction | N | Test | Median A | Median B | P value | Conclusion |
|---|---|---|---|---|---|---|---|---|---|
| Fig. 1A | FSHR vs V2 Bmax | 0.05 | Two-tailed | 5 experiments | Mann-Whitney | 0.3219 | 0.0613 | 0.0079 | ** |
| Fig. 1C | LHCGR vs V2 Bmax | 0.05 | Two-tailed | 5 experiments | Mann-Whitney | 0.1731 | 0.02394 | 0.0079 | ** |
| Fig. 1D | LH vs PBS Bmax | 0.05 | Two-tailed | 5 experiments | Mann-Whitney | 0.1728 | 0.1311 | 0.2222 | ns |
| Fig 1E | FSHR vs LHCGR | 0.05 | Two-tailed | 4 experiments | Mann-Whitney | 0.2287 | 0.2458 | 0.4857 | ns |
| Fig. 1E | FSHR vs V2 | 0.05 | Two-tailed | 4 experiments | Mann-Whitney | 0.2287 | 0.0385 | 0.0286 | * |
| Fig. 1E | FSHR vs V1A | 0.05 | Two-tailed | 4 experiments | Mann-Whitney | 0.2287 | 0.04134 | 0.0286 | * |
| Fig. 1E | FSHR vs V1B | 0.05 | Two-tailed | 4 experiments | Mann-Whitney | 0.2287 | 0.05117 | 0.0286 | * |
| Fig. 1E | FSHR vs CXCR4 | 0.05 | Two-tailed | 4 experiments | Mann-Whitney | 0.0287 | 0.055 | 0.0286 | * |
| Fig. 1E | FSHR vs PTH1 | 0.05 | Two-tailed | 4 experiments | Mann-Whitney | 0.0287 | -0.07665 | 0.0286 | * |
| Fig. 2A | NR vs iPRC3 | 0.05 | Two-tailed | 5 experiments | Mann-Whitney | 101.5 | 78.04 | 0.0079 | ** |
| Fig. 2B | NR vs iPRC3 | 0.05 | Two-tailed | 4 experiments | Mann-Whitney | 95.98 | 73.84 | 0.0286 | * |
| Fig. 2C | NR vs iPRC3 | 0.05 | Two-tailed | 8 experiments | Mann-Whitney | 96.24 | 66.39 | 0.007 | ** |
| Fig. 2D | NR vs iPRC3 | 0.05 | Two-tailed | 8 experiments | Mann-Whitney | 96.24 | 66.39 | 0.007 | ** |
| Fig. 3A | NR vs iPRC3 (LHCGR) | 0.05 | Two-tailed | 5 experiments | Mann-Whitney | 98.29 | 71.98 | 0.0159 | * |
| Fig. 3B | NR vs iPRC3 (LHCGR) | 0.05 | Two-tailed | 5 experiments | Mann-Whitney | 103.1 | 64.97 | 0.0043 | ** |
| Fig. 3D | NR vs iPRC3 (FSHR) | 0.05 | Two-tailed | 4 experiments | Mann-Whitney | 86.2 | 72.08 | 0.0286 | * |
| Fig. 3E | NR vs iPRC3 (FSHR) | 0.05 | Unpaired | 6 experiments | t-test (Holm-Sidak) | 140 | 77.15 | 0.0022 | ** |
| Fig. 4A | NR-NR vs iPRC3-NR | 0.05 | Two-tailed | 6 experiments | Mann-Whitney | 48.91 | 18.29 | 0.0022 | ** |
| Fig. 4A | NR-NR vs iPRC3-iPRC3 | 0.05 | Two-tailed | 6 experiments | Mann-Whitney | 48.91 | 15.99 | 0.0022 | ** |
| Fig. 4A | iPRC3-iPRC3 vs iPRC3-iPRC1 | 0.05 | Two-tailed | 6 experiments | Mann-Whitney | 15.99 | 9.011 | 0.0022 | ** |
| Fig. 4A | iPRC3-iPRC3 vs iPRC1-iPRC3 | 0.05 | Two-tailed | 6 experiments | Mann-Whitney | 15.99 | 8.956 | 0.0022 | ** |
| Fig. 4B | NR-NR vs iPRC3-NR | 0.05 | Two-tailed | 6 experiments | Mann-Whitney | 57.97 | 23.27 | 0.0022 | ** |
| Fig. 4B | NR-NR vs iPRC3-iPRC3 | 0.05 | Two-tailed | 6 experiments | Mann-Whitney | 57.97 | 20.34 | 0.0022 | ** |
| Fig. 4B | iPRC3-iPRC3 vs iPRC3-iPRC1 | 0.05 | Two-tailed | 6 experiments | Mann-Whitney | 20.34 | 12.47 | 0.0022 | ** |
| Fig. 4B | iPRC3-iPRC3 vs iPRC1-iPRC3 | 0.05 | Two-tailed | 6 experiments | Mann-Whitney | 20.34 | 8.981 | 0.0022 | ** |
| Fig. 4E | iPRC3-iPRC1 vs NR-NR Bmax (FSHR) | 0.05 | Two-tailed | 5 experiments | Mann-Whitney | 0.2426 | 0.2991 | 0.0079 | ** |
| Fig. 4F | iPRC3-iPRC1 vs NR-NR Bmax (LHCGR) | 0.05 | Two-tailed | 5 experiments | Mann-Whitney | 0.2198 | 0.2161 | 0.4857 | ns |
| Fig. 5A | EV vs G$\alpha$s (PBS) | 0.05 | Unpaired | 4 experiments | t-test (Holm-Sidak) | 0.170667 | 0.162 | 0.234455 | ns |
| Fig. 5A | EV vs G$\alpha$s (FSH) | 0.05 | Unpaired | 5 experiments | t-test (Holm-Sidak) | 0.18675 | 0.142417 | 0.0008 | * |
| Fig. 5B | EV vs G$\alpha$s (PBS) | 0.05 | Unpaired | 5 experiments | t-test (Holm-Sidak) | 0.2118 | 0.046 | 0.0001 | * |
| Fig. 5B | EV vs G$\alpha$s (LH) | 0.05 | Unpaired | 5 experiments | t-test (Holm-Sidak) | 0.2468 | 0.0508 | 0.0004 | * |
| Fig. 5C | LHCGR with vs w/o PDI (5 ng) | 0.05 | Repeated measures | 3 experiments | 2-way ANOVA (Tukey) | 2.844 | 13.88 | <0.0001 | **** |
| Fig. 5C | LHCGR with vs w/o PDI (15 ng) | 0.05 | Repeated measures | 3 experiments | 2-way ANOVA (Tukey) | 6.607 | 22.6 | <0.0002 | **** |
| Fig. 5C | LHCGR with vs w/o PDI (30 ng) | 0.05 | Repeated measures | 3 experiments | 2-way ANOVA (Tukey) | 8.136 | 23.02 | <0.0003 | **** |
| Fig. 5C | FSHR with vs w/o PDI (5ng) | 0.05 | Repeated measures | 3 experiments | 2-way ANOVA (Tukey) | 6.106 | 7.58 | >0.05 | ns |
| Fig. 5C | FSHR with vs w/o PDI (15 ng) | 0.05 | Repeated measures | 3 experiments | 2-way ANOVA (Tukey) | 6.52 | 8.611 | >0.05 | ns |
| Fig. 5C | FSHR with vs w/o PDI (30 ng) | 0.05 | Repeated measures | 3 experiments | 2-way ANOVA (Tukey) | 7.44 | 8.267 | >0.05 | ns |
| Fig. 5D | EV vs LHCGR | 0.05 | Two-tailed | 6 experiments | Mann-Whitney | 10509 | 70757 | 0.043 | ** |
| Fig. 5D | EV vs FSHR | 0.05 | Two-tailed | 6 experiments | Mann-Whitney | 10509 | 49796 | 0.0931 | ns |
| Fig. 5E | NR vs iPRC3 (untreated) | 0.05 | Two-tailed | 6 experiments | Mann-Whitney | 2.14806 | 1.39577 | 0.0154 | * |
| Fig. 5E | NR vs iPRC3 (PDI) | 0.05 | Two-tailed | 6 experiments | Mann-Whitney | 5.12089 | 2.644 | 0.002 | * |
| Fig. S2 | NR vs iPRC3 | 0.05 | Two-tailed | 3 experiments | Mann-Whitney | 84.5 | 86.04 | >0.999 | ns |
| Fig. S5C | PBS/PDEI vs LH/PDI | 0.05 | Two-tailed | 6 experiments | Mann-Whitney | 70757 | 152901 | 0.0152 | * |
| Fig. S5D | PBS/PDEI vs FSH/PDI | 0.05 | Two-tailed | 4 experiments | Mann-Whitney | 52373 | 349259 | 0.0286 | * |

#### ***Supplementary references***

Stallaert,W., Van Der Westhuizen,E.T., Schönegge,A.-M., *et al.* (2017) Purinergic Receptor Transactivation by the β2-Adrenergic Receptor Increases Intracellular Ca2+ in Nonexcitable Cells. *Mol. Pharmacol.*, **91**, 533–544.

De Pascali,F., Ayoub,M.A., Benevelli,R., *et al.* (2021) Pharmacological Characterization of Low Molecular Weight Biased Agonists at the Follicle Stimulating Hormone Receptor. *Int. J. Mol. Sci.*, **22**, 9850.

Faklaris,O., Cottet,M., Falco,A., *et al.* (2015) Multicolor time-resolved Förster resonance energy transfer microscopy reveals the impact of GPCR oligomerization on internalization processes. *FASEB J.*, **29**, 2235–2246.

Jonas,K.C., Fanelli,F., Huhtaniemi,I.T., *et al.* (2015) Single Molecule Analysis of Functionally Asymmetric G Protein-coupled Receptor (GPCR) Oligomers Reveals Diverse Spatial and Structural Assemblies. *J. Biol. Chem.*, **290**, 3875–3892.

Armstrong,S.P., Seeber,R.M., Ayoub,M.A., *et al.* (2013) Characterization of Three Vasopressin Receptor 2 Variants: An Apparent Polymorphism (V266A) and Two Loss-of-Function Mutations (R181C and M311V). *PLoS ONE*, **8**, e65885.

Vilardaga,J.-P., Frank,M., Krasel,C., *et al.* (2001) Differential Conformational Requirements for Activation of G Proteins and the Regulatory Proteins Arrestin and G Protein-coupled Receptor Kinase in the G Protein-coupled Receptor for Parathyroid Hormone (PTH)/PTH-related Protein. *J. Biol. Chem.*, **276**, 33435–33443.

Marion,S., Kara,E., Crepieux,P., *et al.* (2006) G protein-coupled receptor kinase 2 and β-arrestins are recruited to FSH receptor in stimulated rat primary Sertoli cells. *J. Endocrinol.*, **190**, 341–350.

Wan,Q., Okashah,N., Inoue,A., *et al.* (2018) Mini G protein probes for active G protein-coupled receptors (GPCRs) in live cells. *J. Biol. Chem.*, **293**, 7466–7473.
